# Maternal *sulp-7* promotes molybdenum cofactor homeostasis and embryonic viability in *Caenorhabditis elegans*

**DOI:** 10.64898/2026.12.07.771386

**Authors:** Robin R. Fettig, Brandon Johnson, Sushila Bhattacharya, Jennifer Snoozy, Vanessa J. An, Sophia G. Miller, Martina Ralle, Kurt Warnhoff

## Abstract

Molybdenum is an essential trace metal that becomes biologically active in animals only after its incorporation into the molybdenum cofactor (Moco). Moco is synthesized through an ancient and conserved biosynthetic pathway and is required for the activity of four enzymes that are essential for animal metabolism and survival. Despite well-characterized mechanisms of molybdate transport in prokaryotes, fungi, and plants, how animal cells acquire molybdenum for Moco synthesis remains mysterious. To address this question, we employed the nematode *Caenorhabditis elegans* as a model system. We found that environmental molybdate is bioavailable to *C. elegans,* where it is incorporated into Moco through the endogenous biosynthetic pathway and promotes the activity of sulfite oxidase, a key Moco-requiring enzyme. These findings suggest the existence of an uncharacterized mechanism for molybdate acquisition and utilization in animals. To identify candidate molybdate transporters, we searched the *C. elegans* genome for homologs of plant molybdate transporters and identified a family of eight sulfate permeases (SULPs). We screened animals carrying mutations in *sulp* genes for phenotypes associated with Moco deficiency and found that *sulp-7* is maternally required for embryonic viability during dietary Moco deprivation. Embryonic lethality caused by *sulp-7* loss of function was bypassed by supplemental molybdate and by transgenic expression of the plant molybdate transporter *At*MOT1, consistent with a defect in molybdenum homeostasis. Furthermore, the embryonic lethality displayed by *sulp-7* mutant animals was suppressed by inactivating mutations in *cth-2* or *cdo-1*, established suppressors of Moco and sulfite oxidase deficient phenotypes. Consistent with this genetic observation, *sulp-7* mutant embryos displayed reduced activity of the Moco-requiring sulfite oxidase enzyme. Transgenic analyses revealed that SULP-7 is expressed in the maternal muscle and intestine where it acts to promote embryonic viability. Together, these genetic and biochemical data demonstrate that SULP-7 is a critical regulator of Moco homeostasis in *C. elegans*. Although the precise molecular function of SULP-7 remains unresolved, our findings uncover a previously unrecognized pathway that safeguards embryonic Moco homeostasis and viability during dietary Moco deficiency. This work lays the foundation for understanding new mechanisms of molybdate transport and Moco homeostasis in animals, both within individuals and between generations.

## Introduction

Molybdate is an essential micronutrient required for the synthesis of the molybdenum cofactor (Moco) [1, 2]. Moco is endogenously synthesized from guanosine triphosphate (GTP) through a highly conserved four-step pathway with origins dating back to the last universal common ancestor [3, 4]. During Moco synthesis, the molybdate-derived molybdenum is inserted into the molybdopterin adenosine monophosphate (MPT-AMP) intermediate during the final step of Moco biosynthesis (**Fig. 1A**). Molybdenum insertion is facilitated by MOC-1 in *C. elegans*, homologous to human Geph-E [1, 2, 5–7]. Moco is essential for the activity of four animal enzymes: sulfite oxidase (SUOX), xanthine dehydrogenase (XDH), aldehyde oxidase, and mitochondrial amidoxime reducing component [1, 2]. These enzymes play essential roles in sulfite breakdown and purine catabolism, and loss-of-function mutations in the genes that encode these enzymes can cause disease including isolated sulfite oxidase deficiency and xanthinuria [8–12]. Biallelic mutations in any of the Moco biosynthetic genes can disrupt Moco synthesis and Moco-user enzyme activity resulting in the development of molybdenum cofactor deficiency (MoCD), a rare pediatric disease that results in neonatal lethality [8–10].

**Figure 1:**
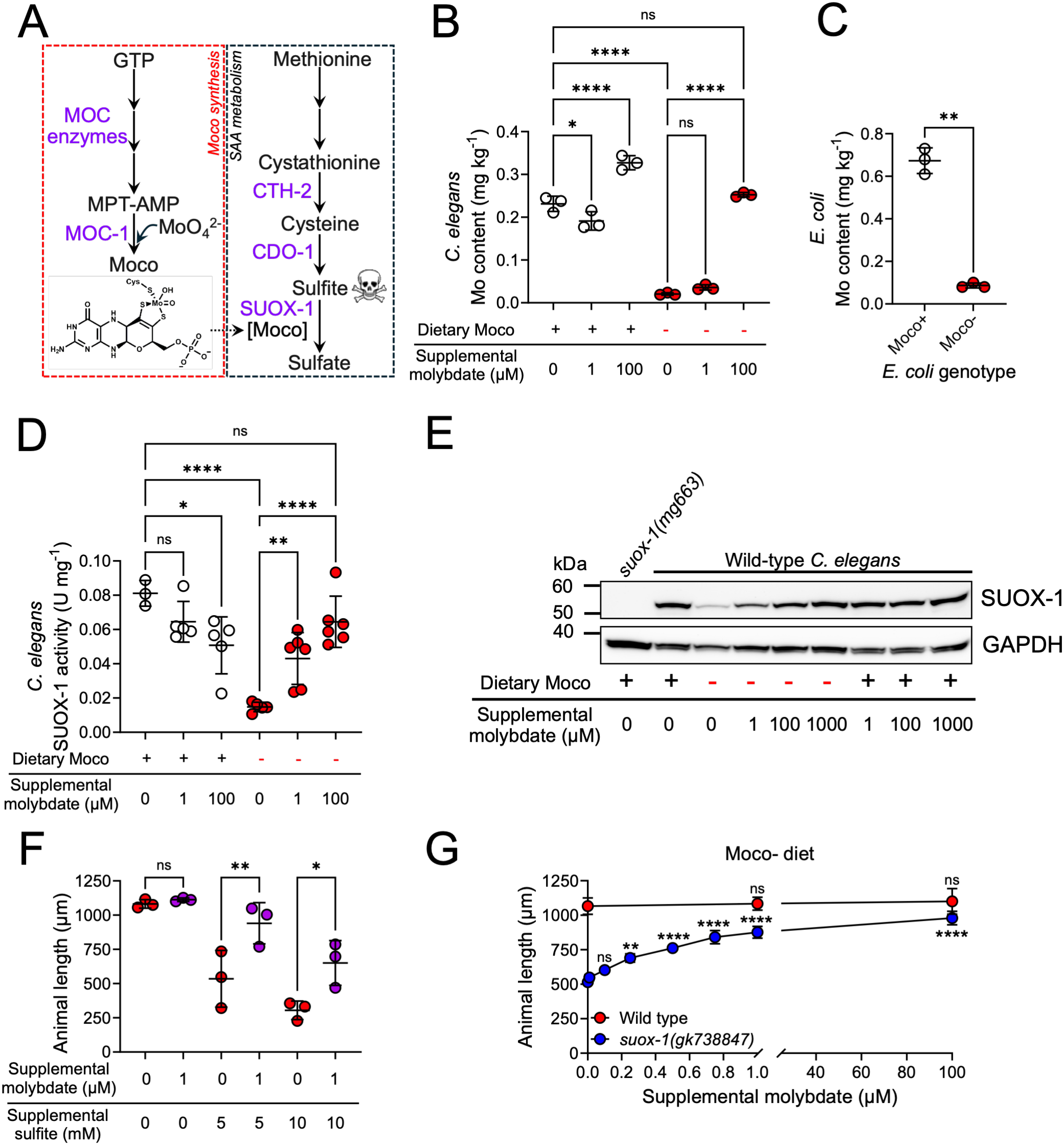
Molybdate promotes SUOX-1 activity and abundance. **A)** Simplified pathways for Moco synthesis and sulfur amino acid (SAA) metabolism in *C. elegans.* MOC enzymes (MOC-2, MOC-3, MOC-4, MOC-5, MOC-6) facilitate endogenous Moco synthesis upstream of MOC-1, the molybdenum insertase. Cystathionase (CTH-2), cysteine dioxygenase (CDO-1), and Moco-requiring sulfite oxidase (SUOX-1) represent key steps in the catabolism of methionine and cysteine. **B)** Molybdenum content was quantified in wild-type *C. elegans* cultured on Moco+ or Moco- *E. coli* supplemented with 0, 1, or 100µM sodium molybdate. n=3 biological replicates. ns, not significant; *, p<0.05; ****, p<0.0001; one-way ANOVA with Šidák’s multiple comparisons test. **C)** Molybdenum content was quantified in Moco+ and Moco- *E. coli*. n=3 biological replicates. **, p< 0.01; Welch’s t-test. **D)** SUOX-1 activity of synchronized wild-type *C. elegans* cultured on Moco+ or Moco- *E. coli* supplemented with 0, 1, or 100µM sodium molybdate. n=3-6 biological replicates. ns, not significant; *, p<0.05; **, p<0.01; ****, p<0.0001; one-way ANOVA with Šidák’s multiple comparisons test. **E)** SUOX-1 protein content was visualized in extracts from *cth-2(mg599); suox-1(mg663) C. elegans* (derived from GR3056) cultured on Moco+ *E. coli* and wild-type *C. elegans* cultured on Moco+, Moco-, or Moco- *E. coli* with supplemental molybdate. GAPDH (1:10000 dilution) is displayed as a loading control. **F)** Animal length was quantified for wild-type *C. elegans* cultured from L1 for 72 hours on Moco- *E. coli* with and without 1µM sodium molybdate and challenged with 0, 5, or 10mM sodium sulfite. n=3 biological replicates with 15 animals measured per replicate. ns, not significant; *, p<0.05; **, p<0.01; one-way ANOVA with Šidák’s multiple comparisons test. **G)** Animal length was quantified for wild-type and *suox-1(gk738847) C. elegans* cultured from L1 for 72 hours on Moco- *E. coli* supplemented with 0, 0.01, 0.1, 0.25, 0.5, 0.75, 1, 25, 100, or 200µM sodium molybdate. n=3 biological replicates with 15 animals measured per replicate. ns, not significant; **, p<0.01; ****, p<0.0001 when compared to the non-supplemented control; one-way ANOVA with Šidák’s multiple comparisons test.

Molybdate must be acquired from the environment or diet to facilitate the synthesis of Moco. Molybdate transport systems remain poorly defined in animals but are well characterized in other model systems, including bacteria, plants, and fungi [13–18]. In bacteria, molybdate transport is mediated by an ABC-type transporter comprised of the ModA, ModB, and ModC subunits [16, 19–23]. The genes encoding Mod proteins reside on a single operon [16, 19–23]. ModA is responsible for binding molybdate within the periplasm, ModB is an integral membrane permease that allows for transport of molybdate across the membrane, and ModC is a cytoplasmic ATPase that hydrolyzes ATP to drive molybdate transport [16, 19–23]. In *Escherichia coli*, the *mod* operon is regulated by ModE, a molybdate-responsive transcription factor [20, 23]. In addition to molybdate, ModA binds tungstate and chromate, metal-containing anions with similar structures to molybdate [24].

Molybdate transporters have also been characterized in eukaryotes [14, 17, 25–28]. In plants, two families of molybdate transporters have been identified, MOT1 and MOT2 [14, 25–28]. In the legume *Medicago truncatula*, MOT1 proteins are implicated in environmental molybdate uptake and molybdate shuttling to nitrogen-fixing rhizobium [25]. In *Arabidopsis thaliana*, there is a network of molybdate transporters responsible for importing molybdate through the roots, exporting it from storage vacuoles, and transporting it within the stem, leaves, and reproductive tissues of the plant [26–31]. In the fungus *Neurospora crassa*, *Nc*MOT1 is involved in environmental molybdate uptake and is homologous to MOT1 proteins in plants [17]. The green algae *Chlamydomonas reinhardtii* encodes molybdate transporters homologous to MOT1 and MOT2 that are required for molybdate transport and the activity of nitrate reductase, a Moco-dependent enzyme [32, 33]. Intriguingly, a human MOT2 homolog (*Hs*MOT2) was shown to transport molybdate when overexpressed in the heterologous *Saccharomyces cerevisiae* system, while its *C. elegans* homolog SAMT-1 has been linked to glycan methylation [33, 34]. In sum, the network of transporters that facilitate molybdenum uptake and distribution in animals remains poorly defined. To address this gap, we employed *C. elegans*, a genetically tractable animal model that has been foundational in understanding metal transport and micronutrient acquisition [5, 6, 35–43].

Studies using *C. elegans* have generated fundamental advances related to the homeostasis of other essential cofactors like heme, zinc, and vitamin B12 [35–38, 44]. *C. elegans* has recently emerged as a powerful model for understanding Moco biology. Like other animals, *C. elegans* synthesize Moco from GTP utilizing six different Moco biosynthetic enzymes (MOC) through a four-step pathway (**Fig. 1A**). *C. elegans* also obtain and utilize Moco from their microbial diet [5, 6, 40]. *C. elegans* lacking the ability to endogenously synthesize Moco cultured on wild-type, Moco replete *E. coli* are surprisingly healthy [5, 6]. However, if *C. elegans* lack both endogenous and dietary Moco sources, they experience embryonic lethality, larval arrest, and death which can be mitigated by supplementation of Moco-protein complexes [5, 6]. Moco-deficient lethality is caused by sulfite accumulation due to inactive SUOX-1 enzyme [40]. Remarkably Moco-deficient lethality is suppressed by loss-of-function mutations in cystathionine gamma lyase (*cth-2*) or cysteine dioxygenase (*cdo-1*) which are essential for the endogenous production of the lethal toxin, sulfite (**Fig. 1A**) [5, 40].

Here we use *C. elegans* to define the biological consequences of molybdate supplementation using biochemical, genetic, and developmental approaches, establishing a framework for understanding the mechanisms of molybdate transport in metazoans. To identify candidate molybdate transporters, we bioinformatically searched for *C. elegans* proteins distantly related to *A. thaliana* MOT1 [28–30], which revealed a family of eight sulfate permeases (SULPs) homologous to human SLC26A transporters [45–48]. Systematic analyses of viable *sulp* mutants identified *sulp-7* as a candidate gene involved in Moco homeostasis. Loss of *sulp-7* caused embryonic lethality in progeny from mothers fed a Moco-deficient diet, a hallmark phenotype of Moco deficiency [5]. We show that *sulp-7* acts maternally in the muscle and intestine to promote embryonic viability, and that its loss-of-function phenotype is suppressed by the inactivation of *cth-2* or *cdo-1*, established suppressors of Moco-deficient lethality [5]. Notably, *sulp-7* embryonic lethality is specifically bypassed by excess supplemental molybdate or transgenic expression of *A. thaliana* MOT1, indicating molybdenum insufficiency. Consistent with this model, *sulp-7* mutant embryos exhibit reduced activity of the Moco-dependent enzyme SUOX-1. Together, these data support a model in which SULP-7 acts maternally to promote embryonic Moco homeostasis and viability.

## Results

### Environmental molybdate is bioavailable to *C. elegans*

To establish a baseline understanding of molybdenum availability in *C. elegans*, we first quantified molybdenum content in wild-type animals grown under various culture conditions. Using inductively coupled plasma mass spectrometry (ICP-MS), we quantified molybdenum content in wild-type *C. elegans* fed wild-type (Moco+) or Δ*moaA* mutant (Moco-) *E. coli.* Intriguingly, wild-type *C. elegans* fed Moco- *E. coli* displayed dramatically reduced molybdenum content compared to animals fed Moco*+ E. coli* (**Fig. 1B**), demonstrating that dietary Moco is a primary source of molybdenum for *C. elegans*. When we assessed molybdenum content of the dietary *E. coli*, we found that Moco- *E. coli* contained substantially reduced molybdenum when compared to Moco+ *E. coli* (**Fig. 1C**). These data suggest that in the absence of Moco-biosynthetic capacity, *E. coli* cells do not retain a substantial reservoir of molybdenum.

We next asked how *C. elegans* molybdenum levels would be impacted by supplementing the growth media with molybdate. When wild-type *C. elegans* were fed Moco+ *E. coli* supplemented with molybdate, we observed only a modest increase in whole animal molybdenum content (**Fig. 1B**). In contrast, the molybdenum content of wild-type *C. elegans* fed a Moco- diet increased significantly upon molybdate supplementation, establishing that molybdate is bioavailable to *C. elegans* (**Fig. 1B**). We did not identify any deviations in zinc, manganese, iron, or copper content in wild-type animals or bacteria under these culture conditions **(Tables S1 and S2).** We conclude that environmental molybdate is bioavailable to *C. elegans* and that dietary Moco significantly contributes to whole animal molybdenum content under nutrient replete conditions.

### Molybdate promotes SUOX-1 abundance and activity

To test the biochemical impact of molybdate supplementation, we measured the activity of SUOX-1, an essential Moco-requiring enzyme. SUOX-1 activity was measured in extracts generated from wild-type *C. elegans* cultured on Moco- *E. coli* with and without supplemental molybdate [40]. We found that 100µM supplemental molybdate increased SUOX-1 activity >4-fold when compared to the non-supplemented control (**Fig. 1D**). In contrast, molybdate supplementation in wild-type *C. elegans* fed Moco+ *E. coli* did not increase SUOX-1 activity (**Fig. 1D**). We speculate that under Moco-replete conditions, *C. elegans* SUOX-1 activity is saturated and cannot be further enhanced by supplemental molybdate. This is supported by the observation that the SUOX-1 activity of wild-type animals fed Moco+ *E. coli* is similar to the activity displayed by wild-type animals fed Moco- *E. coli* supplemented with molybdate (**Fig. 1D**). Together, these data suggest that supplemental molybdate functionally impacts *C. elegans* biochemistry by promoting the activity of SUOX-1, a critical Moco-user enzyme.

Moco is required for SUOX-1 stability and promotes SUOX-1 activity [40, 49, 50]. Given that supplemental molybdate enhanced SUOX-1 activity, we wondered if it also impacted SUOX-1 enzyme levels. To address this, SUOX-1 was visualized from extracts of wild-type *C. elegans* fed Moco+ or Moco- *E. coli* with and without supplemental molybdate. Paralleling our observations of SUOX-1 activity, we found that both dietary Moco and supplemental molybdate promoted SUOX-1 protein accumulation (**Fig. 1E**). No differences in SUOX-1 protein content were observed in wild-type animals fed Moco+ *E. coli* supplemented with molybdate (**Fig. 1E**). No SUOX-1 protein was observed in a *suox-1(mg663)* null mutant (**Fig. 1E**). We conclude that in the absence of dietary Moco, supplemental molybdate promotes both SUOX-1 abundance and activity.

### Molybdate enhances sulfite tolerance

SUOX-1 is an essential enzyme as it oxidizes the reactive toxin sulfite [1, 40, 49]. Given that supplemental molybdate enhances SUOX-1 activity, we hypothesized that this biochemical change may have physiological consequences. To test this hypothesis, we assessed whether supplemental molybdate could impact two readouts of *C. elegans* sulfite tolerance; i) growth on supplemental sulfite and ii) development of a *suox-1* hypomorphic mutant [5, 40]. We first quantified the development of wild-type *C. elegans* cultured with, or without, supplemental molybdate when challenged with exogenous sulfite. We observed that supplemental molybdate promoted sulfite tolerance in wild-type animals fed a Moco+ or Moco- diet (**Fig. 1F, S1A**). We conclude that supplemental molybdate is sufficient to promote sulfite tolerance in *C. elegans*.

To further evaluate the physiological impact of supplemental molybdate, we employed the *suox-1(gk738847)* hypomorphic allele which causes severe developmental delay during Moco insufficiency [5, 40]. We reasoned that supplemental molybdate, which promotes SUOX-1 activity, may restore normal development in *suox-1* hypomorphic mutants cultured on a Moco- diet. Supporting this hypothesis, low µM concentrations of supplemental molybdate rescued the developmental delay displayed by *suox-1(gk738847)* mutant *C. elegans* grown on Moco- *E. coli* (**Fig. 1G**). In contrast, supplemental molybdate was unable to rescue the lethality displayed by a *suox-1* null mutant, demonstrating that some *suox-1* gene product is required for the beneficial effects of supplemental molybdate (**Fig. S1B,C**). Importantly, the efficacious supplemental molybdate concentrations were not toxic to wild-type animals (**Fig. S1D**). Consistent with its impact on SUOX-1 activity (**Fig. 1D**), these data demonstrate that low micromolar concentrations of supplemental molybdate mitigate the physiological consequences of both pharmacological and genetically induced sulfite stress.

### Endogenous Moco biosynthesis is required for the beneficial effects of supplemental molybdate

Because molybdenum must be incorporated into Moco to become biologically active, we hypothesized that supplemental molybdate promotes Moco production through the *C. elegans* biosynthetic machinery. To test this, we employed a *moc-4* mutation that inhibits *C. elegans* Moco biosynthesis [5]. *moc-4(ok2571); suox-1(gk738847)* double mutant *C. elegans* display larval lethality because the *suox-1(gk738847)* allele renders animals highly sensitive to reductions in Moco levels caused by the *moc-4* mutation [40]. We wondered if supplemental molybdate could improve the development of *moc-4; suox-1(gk738847)* double mutant animals, as it does in *suox-1(gk738847)* single mutants. Interestingly, supplemental molybdate did not rescue the larval delay displayed by *moc-4; suox-1(gk738847)* double mutant *C. elegans* cultured with or without dietary Moco (**Fig. 2A, S1E**). These genetic data show that *moc-4* is necessary for supplemental molybdate to promote the development of *suox-1(gk738847)* mutant *C. elegans*.

**Figure 2:**
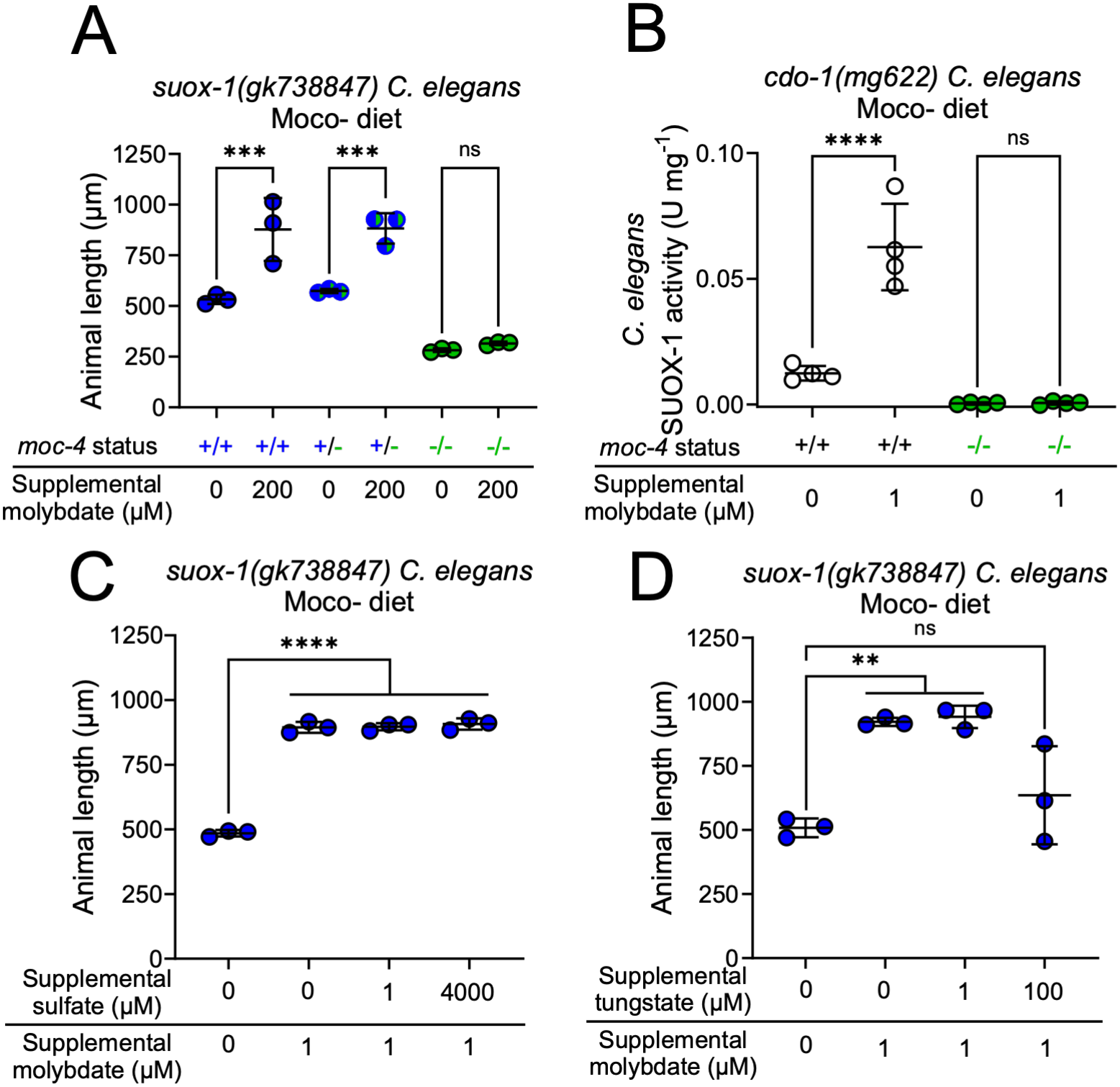
The beneficial effects of molybdate require the endogenous Moco biosynthetic pathway.A) Animal length was quantified for *suox-1(gk738847), moc-4(ok2571)/+; suox-1(gk738847),* and *moc-4(ok2571); suox-1(gk738847)*, the latter two genotypes derived from USD1011, *C. elegans* cultured for 72 hours from L1 on Moco- *E. coli* supplemented with or without 200µM sodium molybdate. n=3 biological replicates with 15 animals measured per replicate. ns, not significant; ***, p<0.001; one-way ANOVA with Šidák’s multiple comparisons test. **B)** SUOX-1 activity was measured in adult *cdo-1(mg622)* and *moc-4(ok2571); cdo-1(mg622) C. elegans* cultured on Moco- *E. coli* supplemented with or without 1µM sodium molybdate. n=4 biological replicates. ns, not significant; ****, p<0.0001; one-way ANOVA with Šidák’s multiple comparisons test. **C)** Animal length was quantified for *suox-1(gk738847) C. elegans* cultured from L1 for 72 hours on Moco- *E. coli* supplemented with and without 1µM sodium molybdate and co-supplemented with 0, 1, or 4000µM sodium sulfate. n=3 biological replicates with 15 animals measured per replicate. ****, p<0.0001; one-way ANOVA with Dunnett’s multiple comparisons test. **D)** Animal length was quantified for *suox-1(gk738847) C. elegans* cultured from L1 for 72 hours on Moco- *E. coli* supplemented with and without 1µM sodium molybdate and co-supplemented with 0, 1, or 100µM sodium tungstate. n=3 biological replicates with 15 animals measured per replicate. ns, not significant; **, p<0.01; one-way ANOVA with Dunnett’s multiple comparisons test.

To further test this model, we directly assayed SUOX-1 activity in *moc*-mutant *C. elegans* cultured on Moco- *E. coli*. *moc*-mutant *C. elegans* are inviable on Moco- *E. coli* due to toxic sulfite accumulation. To bypass this limitation, we employed a second mutation in *cdo-1* which suppresses the Moco-deficient lethality displayed by animals completely devoid of Moco. This allows us to assess SUOX-1 activity during complete Moco deficiency [5, 40]. Similar to our previous observations, supplemental molybdate enhanced SUOX-1 activity in *cdo-1* single mutant animals that can endogenously synthesize Moco (**Fig. 2B**). However, supplemental molybdate did not promote SUOX-1 activity in *moc-4; cdo-1* double mutant animals (**Fig. 2B and S1F**). These data demonstrate that the *C. elegans* Moco biosynthetic pathway is essential for molybdate-mediated SUOX-1 activation. In sum, our results support a model that environmental molybdate is bioavailable and promotes SUOX-1 activation and sulfite tolerance through endogenous Moco biosynthesis, likely as a limiting substrate for endogenous Moco production.

### Molybdate is utilized selectively over related anions

We sought to understand the mechanism by which molybdate is transported in *C. elegans*. We reasoned that *C. elegans*, like prokaryotes, plants, and fungi [16, 17, 21, 25, 27, 28, 33], may possess a dedicated network of proteins to import and distribute molybdate. Alternatively, molybdate may be transported non-specifically through generic transport proteins. To discriminate between these models, we again used the *suox-1(gk738847)* hypomorphic allele which causes severe developmental delay during dietary Moco deficiency that is rescued with supplemental molybdate (**Fig. 1G**) [5, 40]. To test the selectivity of the molybdate transport system, we performed competition experiments. We tested whether related oxyanions interfere with molybdate-mediated rescue of the developmental delay displayed by *suox-1(gk738847)* animals fed Moco- *E. coli*. Co-supplementation with 4,000-fold excess sulfate or an equimolar amount of tungstate did not impact the ability of molybdate to rescue the development of *suox-1(gk738847) C. elegans* fed Moco- *E. coli* (**Fig. 2C,D**). Because *suox-1(gk738847)* animals were hypersensitive to tungstate supplementation (**Fig. 2D and S1G,H**), higher tungstate concentrations could not be evaluated reliably. These findings suggest that *C. elegans* possess a molybdate transport mechanism that discriminates strongly between molybdate and sulfate, although the hypersensitivity of *suox-1(gk738847) C. elegans* to tungstate limited our interpretation of tungstate competition experiments.

### *sulp-7* is required for embryonic viability in the absence of dietary Moco

Our data suggest that the *C. elegans* genome encodes high-affinity and selective molybdate transport machinery, but the exact protein(s) that facilitate this process remain mysterious. While established molybdate transporters exist in prokaryotes and eukaryotes [18–23, 25–33], these molybdate transporters generally lack obvious homologs in *C. elegans*. One notable exception is *C. elegans samt-1* which encodes a transmembrane transport protein homologous to *Hs*MOT2. To identify additional candidate molybdate transporters, we searched the predicted *C. elegans* proteome for remote amino acid sequence relationships to *bona fide* molybdate transport proteins using DELTA-BLAST [45]. This analysis revealed weak homology between members of the sulfate permease (SULP) family and *A. thaliana* MOT1, suggesting this family of proteins may play a role in molybdenum homeostasis (**Fig. 3A**) [28, 30]. The *C. elegans* genome encodes eight members of the SULP transport family (SULP-1 to SULP-8) [48]. We hypothesized that SAMT-1 and/or one or more SULP family members may facilitate molybdate transport in *C. elegans*.

**Figure 3:**
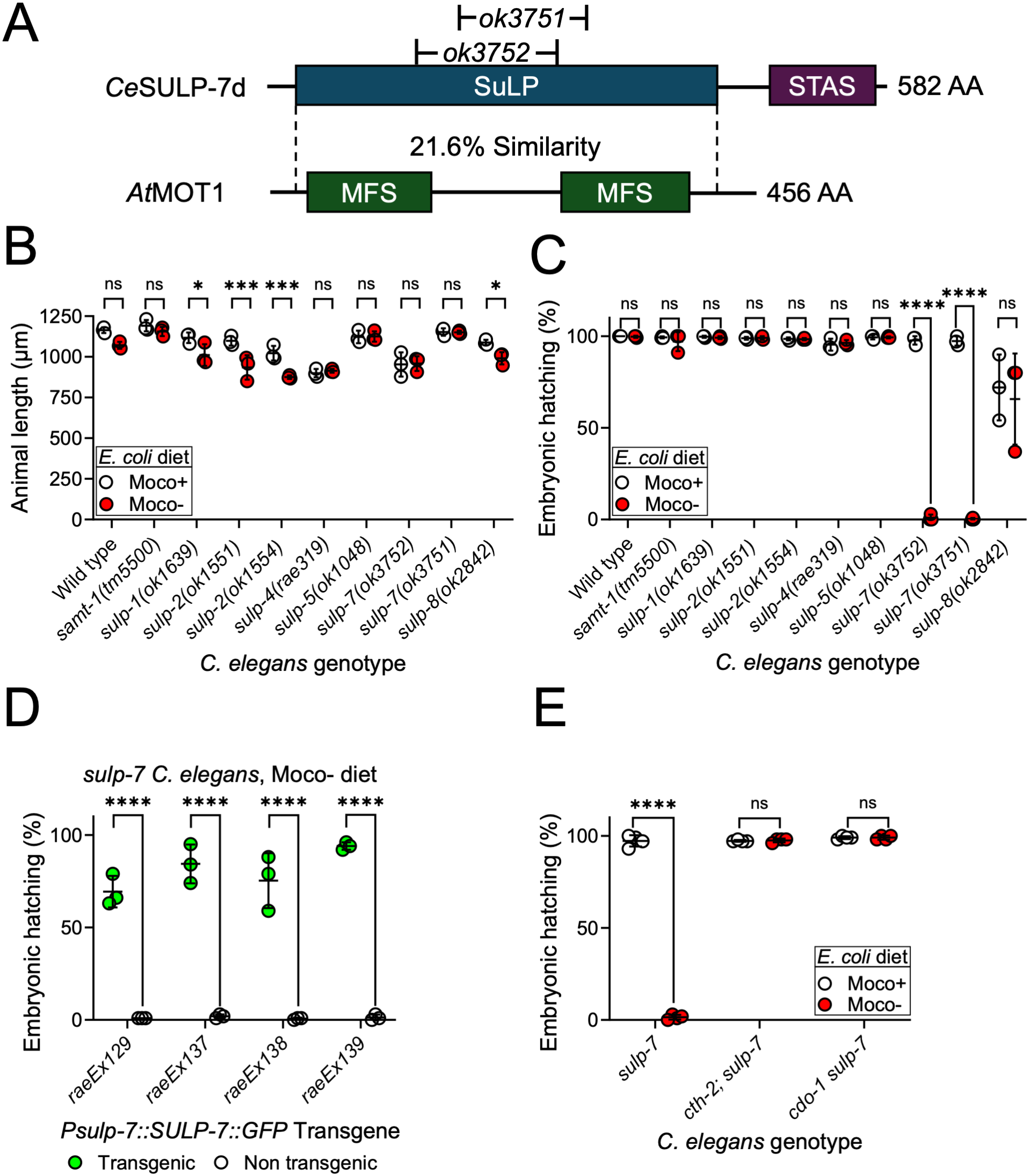
*sulp-7* is required for embryonic viability in the absence of dietary Moco. **A)** Cartoon depicting *C. elegans* SULP-7d and *A. thaliana* MOT1. *sulp-7 ok3751* and *ok3752* deletions mapped to predicted sulfate permease domain of SULP-7d. Percent amino acid similarity between the *C. elegans* SULP-7d sulfate permease domain and *A. thaliana* MOT1 is displayed (EMBL-EBI Clustal Omega). **B)** Animal length and **C)** embryonic hatching were quantified for wild-type, *samt-1*, and *sulp* mutant *C. elegans* cultured on Moco+ and Moco- *E. coli*. n=3 biological replicates with 15 animals measured (**B**) and 81-212 embryos (**C**) assessed per replicate. ns, not significant; *, p<0.05; ***, p<0.001; ****, p<0.0001; one-way ANOVA with Šidák’s multiple comparisons test. **D)** Embryonic hatching of transgenic and non-transgenic *sulp-7(ok3752)* animals expressing *Psulp-7::SULP-7::GFP* was quantified on Moco- *E. coli*. n=3 biological replicates with 27-180 embryos assessed per replicate. ****, p<0.0001; one-way ANOVA with Šidák’s multiple comparisons test. **E)** Embryonic hatching of *sulp-7(ok3752), cth-2(mg599); sulp-7(ok3752)*, or *cdo-1(mg622) sulp-7(ok3752) C. elegans* cultured on Moco+ or Moco- *E. coli* was quantified. n=4 biological replicates with 69-184 embryos assessed per replicate. ns, not significant; ****, p<0.0001; one-way ANOVA with Šidák’s multiple comparisons test.

Given the requirement of molybdate in Moco synthesis, we reasoned that the inactivation of a gene necessary for molybdate transport would phenocopy the loss of endogenous Moco biosynthesis observed in a *moc* mutant. *moc* mutant *C. elegans* display two striking phenotypes, i) when cultured from larvae on Moco- *E. coli*, *moc* mutant animals arrest development during early larval stages and ii) when *moc* mutant animals are deprived of dietary Moco during reproductive adulthood, the subsequent generation displays complete embryonic lethality [5]. Strains with loss-of-function mutations in *samt-1*, *sulp-1, sulp-2, sulp-4, sulp-5, sulp-7*, or *sulp-8* were assayed for these Moco-related phenotypes. *sulp-3* and *sulp-6* mutants were excluded from our analyses as they appear to be essential genes. The *samt-1* and *sulp* mutants assayed were superficially wild-type when cultured on Moco+ *E. coli* and developed at a relatively normal rate when cultured on either Moco+ or Moco- *E. coli* from the first larval stage (**Fig. 3B,C**). However, we note that *sulp-1*, *sulp-2*, and *sulp-8* mutant animals displayed a subtle developmental delay when cultured on Moco- *E. coli* (**Fig. 3B**). In contrast, embryonic viability assays revealed a striking result: two independent *sulp-7* deletion alleles, *ok3751* and *ok3752*, caused complete embryonic lethality when animals were cultured on Moco- *E. coli* (**Fig. 3C**). Importantly, *sulp-7* mutants showed no hatching defect when cultured on Moco+ *E. coli* and no defects in larval development when cultured with or without dietary Moco (**Fig. 3B,C**). Loss of *samt-1* or other individual *sulp* family members did not impact embryonic hatching under Moco-deficient culture conditions (**Fig. 3C**). To confirm that loss of *sulp-7* was causative for the embryo hatching defect during dietary Moco insufficiency, we engineered rescue constructs expressing GFP-tagged (C-terminal) SULP-7 under the control of the native *sulp-7* promoter (*Psulp-7::SULP-7::GFP*). The *Psulp-7::SULP-7::GFP* transgene rescued the embryonic lethal phenotype of *sulp-7* mutant animals in four independent transgenic lines (**Fig. 3D**). Together, these data demonstrate that *sulp-7* is necessary for embryonic viability during dietary Moco deficiency and identify *sulp-7* as a candidate molybdate transporter that may play a role in endogenous Moco synthesis.

We also explored the timing of dietary Moco requirements by shifting *sulp-7* mutant *C. elegans* between Moco+ and Moco- conditions at the L4 stage, just prior to reproductive adulthood. Animals shifted from Moco- to Moco+ *E. coli* displayed wild-type hatching rates, whereas animals shifted from Moco+ to Moco- *E. coli* exhibited highly variable embryonic lethality (**Fig. S2A,B**), suggesting that dietary Moco availability shortly before reproductive adulthood can mitigate the developmental defects caused by loss of *sulp-7*.

To test whether the embryonic lethality displayed by *sulp-7* mutant animals cultured on a Moco- diet was due to Moco deficiency, we employed loss-of-function mutations in *cth-2* or *cdo-1*, established suppressors of Moco-deficient phenotypes [5]. CTH-2 and CDO-1 promote sulfite accumulation, a lethal toxin during Moco deficiency due to inactivation of the Moco-requiring SUOX-1 enzyme **(Fig. 1A)** [5]. Embryonic lethality displayed by *sulp-7* mutant animals cultured on Moco- *E. coli* was completely suppressed by loss-of-function mutations in *cth-2* or *cdo-1* (**Fig. 3E**). These results demonstrate that *cth-2* and *cdo-1* are required for the embryonic lethal phenotype displayed by *sulp-7* mutant embryos and support the model that *sulp-7* is playing a role in promoting Moco biosynthesis.

### *sulp-7* embryonic lethality is caused by molybdenum insufficiency

If SULP-7 functions in molybdate homeostasis, as suggested by its homology to *A. thaliana* MOT1, then excess molybdate may bypass the requirement for *sulp-7* and restore embryonic viability during dietary Moco deficiency. Consistent with this model, excess supplemental molybdate completely rescued the embryonic lethality of *sulp-7* animals cultured on Moco- *E. coli* (**Fig. 4A**). Supplementation with 1µM molybdate increased the hatching rate of *sulp-7* loss-of-function embryos to ∼40% while 5µM supplemental molybdate provided complete rescue (**Fig. 4A**). Notably, molybdate rescue does not appear to occur through a bacterial intermediate as Moco- *E. coli* cultured separately in excess molybdate failed to restore embryonic viability in *sulp-7* mutants (**Fig. S2C**). Furthermore, sulfate and tungstate, supplemented at non-toxic concentrations, neither impaired molybdate-mediated rescue nor rescued the embryonic hatching defects of *sulp-7* mutants on their own (**Fig. 4B,C, S2D**). Surprisingly, wild-type animals cultured on Moco- *E. coli* had reduced embryonic viability when supplemented with tungstate which was mitigated by supplemental molybdate or dietary Moco (**Fig. S2E,F**). Taken together, these data show that molybdate supplementation specifically and selectively rescues *sulp-7* embryonic lethality on Moco- *E. coli*.

**Figure 4:**
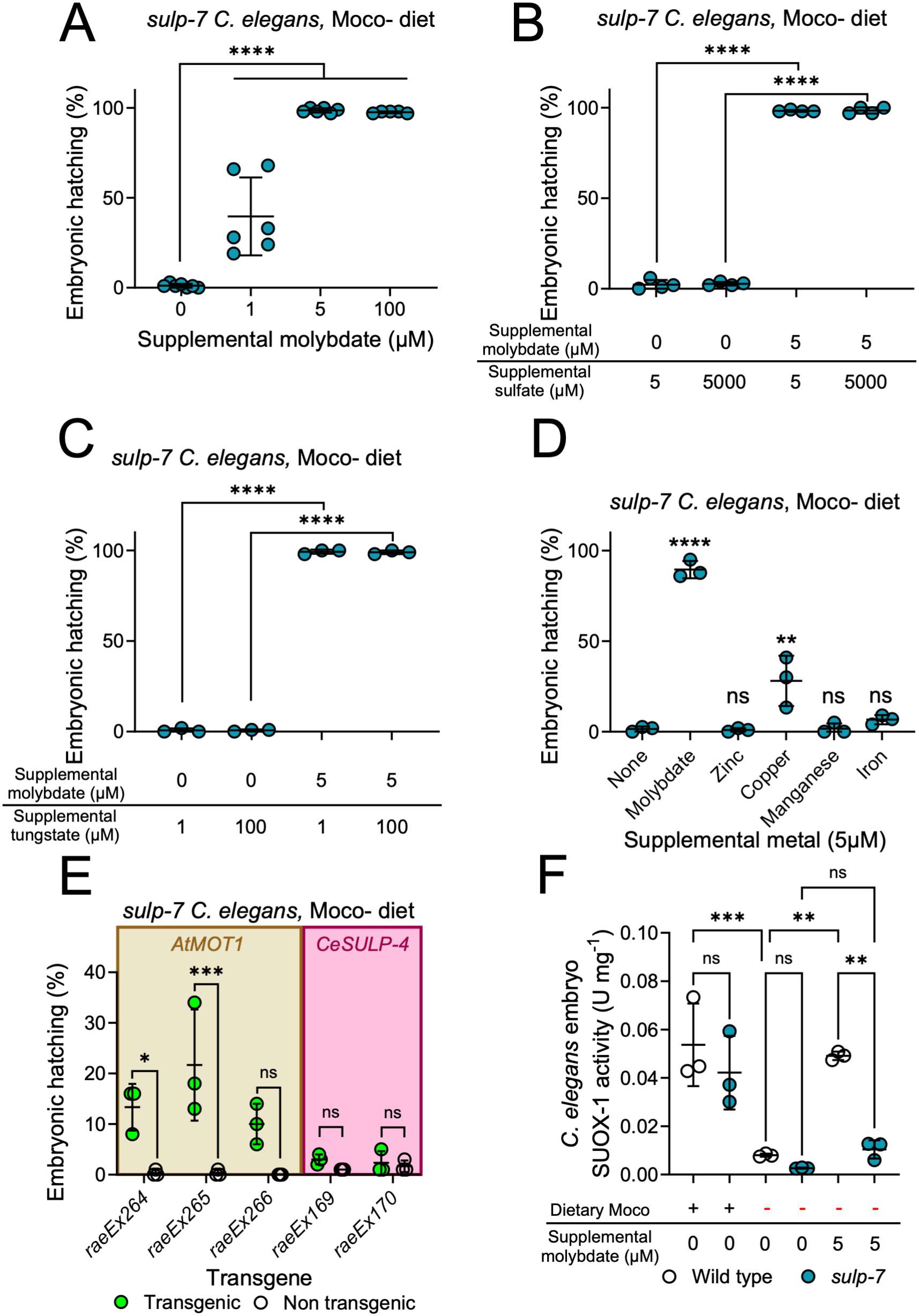
*sulp-7* embryonic lethality is caused by molybdenum insufficiency. Embryonic hatching of *sulp-7(ok3752)* progeny from mothers cultured on Moco- *E. coli* supplemented with **A)** sodium molybdate, **B)** sodium molybdate and sodium sulfate, or **C)** sodium molybdate and sodium tungstate was quantified. N=3-7 biological replicates with 82-263 embryos assessed per replicate. ****, p<0.0001; one-way ANOVA with Dunnett’s **(A)** or Šidák’s **(B, C)** multiple comparisons test. **D)** Embryonic hatching of *sulp-7(ok3752)* progeny from mothers cultured on NAMM with Moco- *E. coli* supplemented with or without 5µM molybdate, zinc, copper, manganese, or iron was quantified. N=3 biological replicates with 41-180 embryos assessed per replicate. Ns, not significant; **, p<0.01; ****, p<0.0001 when compared to the non-supplemented control; one-way ANOVA with Dunnett’s multiple comparisons test. **E)** Embryonic hatching of transgenic and non-transgenic *sulp-7(ok3752) C. elegans* expressing *Psulp-7::AtMOT1* or *Psulp-7::SULP-4::GFP* was quantified on Moco- *E. coli*. n=3 biological replicates with 104-236 embryos assessed per replicate. Ns, not significant; *, p<0.05; ***, p<0.001; one-way ANOVA with Šidák’s multiple comparisons test. **F)** SUOX-1 activity was measured in embryos from wild-type or *sulp-7(ok3752) C. elegans* cultured on Moco+ or Moco- *E. coli* supplemented with or without 5µM sodium molybdate. n=3 biological replicates. Ns, not significant; **, p<0.01; ***, p<0.001; one-way ANOVA with Šidák’s multiple comparisons test.

To further assess the specificity of this response, we cultured *sulp-7* mutant animals on a Moco- diet with equimolar non-toxic concentrations of supplemental molybdate, zinc, copper, manganese, or iron (**Fig. S2G**) [39]. We found that only supplemental molybdate could completely restore embryonic viability to *sulp-7* mutant animals (**Fig. 4D**). While zinc, manganese, and iron had no impact, copper supplementation restored 28% embryonic viability in *sulp-7* mutant *C. elegans* on Moco- *E. coli* (**Fig. 4D**). We speculate that copper supplementation may improve the *sulp-7* mutant phenotype through the autooxidation of sulfites into sulfates or by promoting the activity of a copper-dependent enzyme that alleviates the physiological stress associated with Moco deficiency [51–53]. Taken together, these results strongly suggest that the embryonic defect in *sulp-7* mutants is caused by molybdenum insufficiency.

If *sulp-7* mutants are inviable during dietary Moco deficiency because of an inability to efficiently transport molybdate, we reasoned that transgenic expression of a *bona fide* molybdate transporter might rescue this phenotype. To test this, we expressed *A. thaliana* MOT1 (*At*MOT1), which also shares weak homology to SULP-7 (**Fig. 3A**), in *sulp-7* mutant animals [28–30, 45]. We engineered a transgene where *At*MOT1 was expressed under the control of the *sulp-7* promoter (*Psulp-7::AtMOT1*). Remarkably, the *Psulp-7::AtMOT1* transgene partially rescued the embryonic hatching defect displayed by *sulp-7* mutant animals fed a Moco- diet (**Fig. 4E, S3A**). This rescue was specific to *At*MOT1 as overexpression of a related *C. elegans* sulfate permease, SULP-4, (*Psulp-7::SULP-4::GFP*) had no impact on the embryonic hatching of *sulp-7* mutant animals fed a Moco- diet (**Fig. 4E, S3A,B**). In contrast, overexpression of SULP-7 at the *sulp-4* site of action (*Psulp-4::SULP-7::GFP*), the excretory cell, partially rescued the *sulp-4* mutant phenotype, xanthine stone formation (**Fig. S3C,D**) [54]. Taken together, these data indicate that *sulp-7* embryonic lethality is caused by molybdenum insufficiency that can be bypassed by the heterologous expression of a *bona fide* plant molybdate transporter or supplementation with excess dietary molybdate.

### *sulp-7* is required for molybdate-mediated activation of embryonic SUOX-1

Collectively, our genetic and supplementation experiments support a role for SULP-7 in molybdenum (and Moco) homeostasis. As SUOX-1 is the essential Moco-dependent enzyme, we next assessed SUOX-1 activity as a biochemical readout of Moco availability. We tested the impact of *sulp-7* inactivation on SUOX-1 activity in both adults and embryos. Compared to wild type, *sulp-7* mutant adults displayed a subtle reduction in SUOX-1 activity when cultured on a Moco+ diet (**Fig. S4A**). *sulp-7* mutant adults had a similar subtle change in molybdenum content and no observable change in SUOX-1 protein abundance (**Fig. S4B,C)**. We did not identify any deviations in zinc, manganese, or copper content between wild-type and *sulp-7* adult *C. elegans* (**Table S3**). *sulp-7* adults cultured on Moco- *E. coli* displayed a modest increase in Fe content compared to wild type (**Table S3**). As observed in adults, wild-type embryos displayed markedly reduced SUOX-1 activity when their mothers were cultured on a Moco- diet, and this reduction was reversed by molybdate supplementation (**Fig. 4F**). SUOX-1 activity of *sulp-7* mutant embryos was indistinguishable from wild-type animals cultured on Moco+ *E. coli* and was similarly reduced when mothers were cultured on Moco- *E. coli* (**Fig. 4F**). However, unlike wild-type embryos, SUOX-1 activity in *sulp-7* mutant embryos cultured on Moco- *E. coli* was not significantly increased by molybdate supplementation (**Fig. 4F**). We did not observe any substantial differences in SUOX-1 protein content between wild-type and *sulp-7* mutant embryos (**Fig. S4C**). These data demonstrate that *sulp-7* is required for molybdate-mediated activation of embryonic SUOX-1.

### SULP-7 is expressed and functions in the muscle and intestine to promote embryonic viability

To identify the site of action of SULP-7, we used transgenic *sulp-7* mutant *C. elegans* expressing the functional *Psulp-7::SULP-7::GFP* translational fusion (**Fig. 5A**). We observed SULP-7::GFP expression in multiple tissues including the pharynx, intestine, and body wall muscle (**Fig. 5A**). This expression pattern is consistent with previous reports of a *Psulp-7::GFP* transcriptional fusion [48]. Higher magnification imaging showed SULP-7::GFP localization to the plasma membrane of body wall muscle cells as well as the lateral junctions and basolateral membrane of intestinal cells (**Fig. 5B,C**). In adult animals, we also observed dim SULP-7::GFP localization to the gonadal sheath (**Fig. 5D**). Importantly, the *Psulp-7::SULP-7::GFP* transgene rescued the embryonic lethal phenotype displayed by *sulp-7* mutant *C. elegans* cultured on Moco- *E. coli*, suggesting the observed SULP-7::GFP expression pattern reflects sites where SULP-7 acts to promote embryonic viability (**Fig. 3D and 5E**).

**Figure 5:**
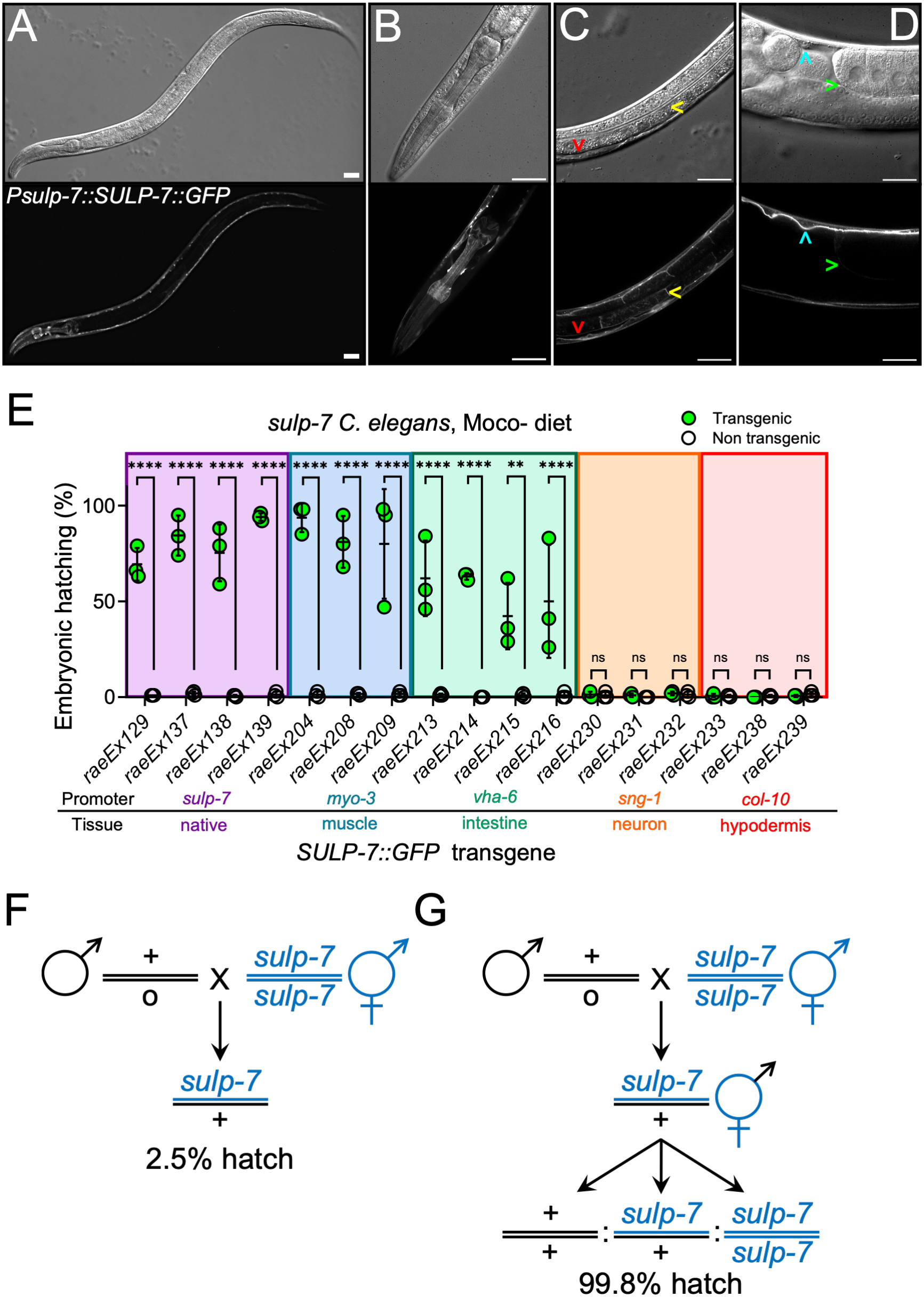
SULP-7 functions maternally in the body wall muscle and intestine to promote embryonic viability. **A-D)** Differential interference contrast (upper) and fluorescence (lower) images of L4 (**A-C**) or adult (**D**) *sulp-7(ok3752) C. elegans* expressing *Psulp-7::SULP-7::GFP*. Arrowheads indicate SULP-7::GFP localization. **C**) The red arrowhead indicates basolateral intestinal membrane and the yellow arrowhead indicates the junction between intestinal cells. **D**) The blue arrowhead indicates muscle cell membrane and the green arrowhead indicates dim expression in the gonadal sheath. Scale bar is 25µm. **E)** Embryonic hatching of transgenic and non-transgenic *sulp-7(ok3752) C. elegans* expressing *SULP-7::GFP* under the control of the *sulp-7*, *myo-3*, *vha-6*, *sng-1*, or *col-10* promoters was quantified on Moco-*E. coli*. Note, data displayed for the *sulp-7* promoter are the same as those presented in Fig. 3D. n=3 biological replicates with 27-202 embryos assessed per replicate. ns, not significant; **, p<0.01; ****, p<0.0001; one-way ANOVA with Šidák’s multiple comparisons test. **F)** Embryonic hatching of progeny from *sulp-7(ok3752)* mothers mated with wild-type males was quantified on Moco-*E. coli*. n=4 biological replicates with 731 embryos assessed across all replicates. **G)** Embryonic hatching of progeny from *sulp-7(ok3752)/+* mothers was quantified on Moco-*E. coli*. n=4 biological replicates with 573 embryos assessed across all replicates.

To determine in which tissues SULP-7 acts to promote embryonic viability, we performed tissue-specific rescue experiments. Transgenic *sulp-7* mutant *C. elegans* expressing SULP-7::GFP under the control of muscle (*myo-3*), intestinal (*vha-6*), neuronal (*sng-1*), or hypodermal (*col-10*) promoters were generated and assessed for rescue of *sulp-7* loss of function. SULP-7::GFP expression in the body wall muscle or intestine was sufficient to rescue embryonic lethality displayed by *sulp-7* mutants whereas expression in neurons or the hypodermis was not (**Fig. 5E**). Tissue-specific transgenes displayed the expected SULP-7::GFP localization pattern and showed no evidence of toxicity (**Fig. S5A,B**). These data strongly suggest that SULP-7 is acting in the muscle and/or intestine to promote embryonic viability when animals are deprived of dietary Moco.

### Maternal *sulp-7* is sufficient to promote embryonic viability during dietary Moco deficiency

Given that *sulp-7* mutant phenotypes manifest in embryos, we sought to determine if *sulp-7* was acting maternally or embryonically to promote embryonic development. To test this, we quantified the hatching rate of heterozygous (*sulp-7/+*) embryos generated by mating wild-type *C. elegans* males to homozygous *sulp-7* mutant hermaphrodites (**Fig. 5F**). We found that only 2.5% of *sulp-7/+* embryos hatched when their *sulp-7* homozygous mutant mothers were cultured on Moco- *E. coli*, similar to their *sulp-7/sulp-7* homozygous counterparts (**Fig. S5C**). We conclude that embryonic *sulp-7* is not sufficient to promote embryonic viability in the absence of maternal dietary Moco.

To determine the role of maternal *sulp-7* in promoting embryonic viability, we quantified the hatching rate of embryos from heterozygous (*sulp-7/+*) mothers and homozygous (*sulp-7/sulp-7*) control mothers cultured on Moco- *E. coli*. We observed that 99.8% of the embryos from *sulp-7/+* mothers hatched and were viable (**Fig. 5G**). Since no embryonic lethality was observed, we infer that the *sulp-7/sulp-7* homozygous progeny, which were expected to account for 25% of the population, did not exhibit a hatching defect. Consistent with our previous experiments, only 0.3% of embryos hatched from control homozygous *sulp-7* mothers (**Fig. S5D**). We conclude that maternal *sulp-7* is sufficient to promote embryonic viability during dietary Moco deficiency. These results are consistent with a model that maternal SULP-7 activity is required to facilitate embryonic development. However, we cannot exclude the possibility that maternal *sulp-7* gene products (mRNA or protein) are being deposited into embryos and thus promoting embryonic viability. Collectively, our data support a model in which maternal SULP-7 promotes embryonic viability during dietary Moco deficiency by facilitating molybdate availability for Moco biosynthesis and subsequent SUOX-1 activity.

## Discussion

### Moco is the primary intracellular reservoir of molybdenum

Molybdenum is an essential trace metal required for Moco biosynthesis. Here we evaluated molybdenum levels in *C. elegans,* an emerging system for studies of Moco biology [5, 6, 40, 41]. Although essential, molybdenum was present at exceptionally low abundance in *C. elegans.* Indeed, total molybdenum levels (0.23 mg kg^−1^) were lower than those of copper (0.57 mg kg^−1^), a trace metal that itself is subject to strict cellular homeostatic control [55]. Consistent with a lack of excess free molybdate, *E. coli* lacking the ability to synthesize Moco contained dramatically less molybdenum than their Moco-producing counterparts. This interpretation is consistent with an earlier observation in *E. coli* where intracellular molybdenum was nondialyzable even when cells were cultured in excess molybdate [56]. Notably, *C. elegans* fed these Moco-deficient bacteria were also molybdenum insufficient, demonstrating that dietary Moco produced by bacteria is the major source of molybdenum for *C. elegans* cells under nutrient-replete conditions. Together, these findings indicate that dietary Moco is a major determinant of cellular molybdenum content and support a model in which most molybdenum in *C. elegans* and *E. coli* resides within Moco and Moco-containing proteins rather than as free molybdate.

Although dietary Moco produced by bacteria appears to be the predominant source of molybdenum for *C. elegans* under nutrient-replete conditions, our data demonstrate that *C. elegans* can also accumulate molybdenum directly from the environment when molybdate is abundant, independent of bacterial Moco synthesis. These findings imply the existence of molybdate uptake mechanisms capable of increasing intracellular molybdenum levels when dietary Moco is limiting. An important question is therefore how excess molybdenum is stored. Unlike another essential metal, zinc, which can be actively sequestered in lysosome-related organelles [57, 58], our data do not support the existence of a large pool of biologically inactive molybdenum. Instead, excess molybdenum increased both SUOX-1 abundance and sulfite oxidase activity, suggesting that additional molybdenum is converted into Moco and incorporated into Moco-dependent enzymes. This interpretation is consistent with previous studies demonstrating that Moco is required for sulfite oxidase maturation and abundance [40, 49, 50]. Because free Moco is inherently unstable, stabilization within Moco-dependent proteins may represent the primary mechanism by which excess molybdenum is retained in the animal [6, 59, 60]. We therefore favor a model in which increased environmental molybdenum promotes the synthesis of enzyme-bound Moco, allowing molybdenum to accumulate in a biologically active and stable form.

### Evidence for high- and low-affinity molybdate transport systems in *C. elegans*

In bacteria and plants, molybdate uptake is mediated by both high-affinity and low-affinity transport systems allowing organisms to acquire this essential micronutrient across a wide range of environmental conditions [14, 17, 20–22, 25–31]. While comparable systems have yet to be rigorously defined in animals, evidence for a human molybdate transporter, *Hs*MOT2, has emerged from bioinformatic analyses and heterologous transport assays, although its physiological role *in vivo* remains to be established [33]. Several of our observations suggest that high- and low-affinity molybdate transport systems may exist in *C. elegans*. Supplementation with low micromolar concentrations of molybdate elicited multiple biochemical and physiological responses including increased molybdenum accumulation, increased SUOX-1 activity and abundance, increased sulfite tolerance, and rescue of the developmental defects displayed by *suox-1* hypomorphic animals grown on Moco- *E. coli*. These responses required an intact Moco biosynthetic pathway, indicating that environmental molybdate must be converted into Moco prior to eliciting these effects. The ability of trace amounts of supplemental molybdate to alter animal molybdenum content, Moco-dependent enzyme activity, and organismal fitness is consistent with the existence of an efficient molybdate uptake system. The observation that these effects are not efficiently competed by related oxyanions supports the model that this system is selective for molybdate. Additional evidence for a dedicated molybdate transport pathway comes from our studies of *sulp-7.* Loss of *sulp-7* caused embryonic lethality during dietary Moco deficiency that was specifically rescued by molybdate supplementation and not related anions or other metals. This specificity argues against a general defect in anion transport and supports a role for SULP-7 in molybdate transport. Together, these findings support the hypothesis that SULP-7 facilitates, either directly or indirectly, a high-affinity molybdate transport pathway that is conditionally essential during dietary Moco insufficiency.

At the same time, our data indicate that SULP-7 is unlikely to be the sole mechanism for molybdate transport. Loss of *sulp-7* caused embryonic lethality during dietary Moco deficiency that was rescued by molybdate supplementation. At first glance, this result appears paradoxical. If SULP-7 is required for molybdate transport, how does exogenously supplied molybdate enter *sulp-7* mutant animals to restore Moco synthesis and viability? One possibility is that molybdate enters through non-specific anion transport systems when environmental concentrations are sufficiently high. Alternatively, *C. elegans* may possess additional molybdate transport pathways with lower affinity yet still retain substrate selectivity. Our data are consistent with the latter model. Molybdate-mediated rescue of *sulp-7* loss of function was resistant to competition by excess sulfate or tungstate, indicating that the rescue mechanism retains a preference for molybdate. Together, these findings support a model in which SULP-7 facilitates a high-affinity molybdate transport pathway that is particularly important when dietary Moco is limited, while one or more additional low-affinity but selective transport systems can support molybdate transport when environmental concentrations increase.

### SULP-7 promotes molybdate homeostasis in *C. elegans*

Several observations support the hypothesis that SULP-7 functions in molybdate transport. SULP-7 was initially identified through its weak homology to the plant molybdate transporter MOT1 [28–30]. This relationship is strengthened by the finding that heterologous expression of *A. thaliana* MOT1 partially rescued the embryonic lethality of *sulp-7* mutants whereas expression of the related sulfate permease SULP-4 does not. In addition, loss of *sulp-7* causes embryonic lethality during dietary Moco deficiency that is rescued in a dose-dependent manner by supplemental molybdate. This rescue is highly specific, as molybdate was the only tested metal or oxyanion capable of fully restoring viability. Together, these findings strongly suggest that SULP-7 promotes molybdenum homeostasis and may function as a molybdate transporter.

Additional biochemical and genetic evidence links SULP-7 to molybdate transport and Moco synthesis. Supplemental molybdate restored SUOX-1 activity in wild-type embryos cultured on Moco- *E. coli*, but not in *sulp-7* mutant embryos. Thus, *sulp-7* is necessary for the beneficial effect of environmental molybdate supplementation on embryonic SUOX-1 activity. Notably, this biochemical phenotype contrasts with the complete rescue of embryonic lethality observed when *sulp-7* mutants cultured on Moco- *E. coli* were supplemented with molybdate. These findings suggest that the SUOX-1 activity assay, while a valuable indicator of Moco-dependent enzyme function, may not be sufficiently sensitive to detect modest increases in activity that nevertheless distinguish viability from lethality. Consequently, small changes in SUOX-1 activity that fall below the threshold for statistical significance may have substantial biological significance.

Genetic evidence further supports the conclusion that loss of *sulp-7* impairs Moco-dependent sulfite detoxification. The embryonic lethality of *sulp-7* mutants is completely suppressed by mutations in *cth-2* or *cdo-1*, established suppressors of Moco deficiency that limit the endogenous production of toxic sulfite [5]. These observations indicate that the primary consequence of *sulp-7* loss is disruption of Moco-dependent sulfite detoxification, a phenotype expected from defective molybdate utilization. Although these data support a role for SULP-7 in molybdate homeostasis and Moco synthesis, they do not establish that SULP-7 directly transports molybdate. It therefore remains possible that SULP-7 promotes molybdate utilization indirectly. Distinguishing between these possibilities will require future biochemical studies.

Understanding the mechanisms by which molybdate is transported in *C. elegans* may inform our broader understanding of how molybdate is mobilized in humans. The *C. elegans* family of sulfate permeases are homologous to the human SLC26A family of solute carrier proteins [48]. SLC26A family members transport a diverse set of anions including chloride, bicarbonate, sulfate, and oxalate [61–65]. Pathogenic mutations in genes encoding SLC26A family members are associated with multiple human diseases including hearing loss, thyroid goiter, and kidney disease [46, 47, 66–68]. Our findings in *C. elegans* raise the possibility that one or more SLC26A family members may contribute to molybdate transport and molybdenum homeostasis in humans.

### Maternal SULP-7 promotes embryonic molybdenum cofactor homeostasis

Our tissue-specific and maternal-rescue experiments suggest that SULP-7 functions in maternal intestine or body wall muscle to promote embryonic development. While expression of a putative molybdate transporter in the intestine is consistent with a role in nutrient distribution, the ability of muscle-specific SULP-7 expression to rescue embryonic lethality was unexpected. This finding suggests that body wall muscle plays an active role in molybdenum or Moco homeostasis. In *C. elegans*, muscle cells are not only required for locomotion but also contribute to gonadal sheath development, a tissue critical for oocyte maturation [69–73]. Interestingly, we previously found that muscle-specific expression of the molybdenum insertase *moc-1*, which catalyzes the final step of Moco synthesis, partially rescues the larval lethality of *moc-1* mutants cultured on Moco- *E. coli* [5]. Together, these observations raise the possibility that muscle cells contribute to molybdenum utilization, Moco synthesis, or nutrient provisioning to the developing germline.

Our genetic analyses further revealed that maternal, but not embryonic, SULP-7 is sufficient to support embryonic viability during dietary Moco deficiency. This finding places the critical requirement for SULP-7 in maternal tissues and suggests that embryonic lethality results from a failure to provide the developing embryo with an essential factor. Similar maternal provisioning mechanisms have been described for other cofactors in *C. elegans*, including HRG-3-mediated heme delivery and MRP-5-mediated vitamin B12 transport from the mother to developing offspring [44, 74, 75]. Our results extend these concepts to molybdenum homeostasis in *C. elegans* and indicate that maternal SULP-7 activity is required to establish an environment that supports Moco-dependent metabolism and proper embryonic development. In mammals, the placenta allows for the transport of essential metals for fetal development including zinc, copper, manganese, and selenium [76–78]. In addition to metals, essential vitamins are also transported across the placenta to promote fetal development including vitamin B12, vitamin B6, and vitamin D [79–82]. Here we establish a tractable animal model for future studies in dissecting the molecular mechanisms of molybdenum provisioning between mother and progeny.

An important unresolved question is what is being transferred from mother to progeny in a SULP-7-dependent manner. One model is that SULP-7 promotes maternal distribution of molybdate, allowing molybdate to be delivered to embryos where it is incorporated into newly synthesized Moco. Alternatively, SULP-7 may support Moco synthesis within maternal tissues, with Moco itself subsequently transferred to the developing embryo. Distinguishing between these models will be an important goal of future studies and should provide further insight into how molybdenum-dependent metabolism is maintained across generations.

### The emerging biological functions of *C. elegans* SULP transporters

The studies described here, together with our previous characterization of SULP-4 [54], begin to reveal substantial functional specialization within the *C. elegans* SULP transporter family. SULP-4 and SULP-7 share extensive sequence similarity and belong to a family of predicted sulfate permeases, yet the biological processes influenced by these proteins appear distinct [48]. We previously demonstrated that SULP-4 protects against xanthine stone formation in animals lacking XDH-1 activity and is required for normal developmental rate and embryonic hatching [54]. Collectively, these phenotypes support a model in which SULP-4 promotes osmotic balance and general physiological homeostasis, consistent with its expression in the excretory cell. In contrast, the phenotypic consequences of *sulp-7* deficiency are strikingly specific. Loss of *sulp-7* produces little apparent defect under standard conditions but causes profound developmental consequences during dietary Moco deficiency. These findings place SULP-7 directly within the endogenous Moco synthesis pathway and suggest that it has evolved a specialized role distinct from that of SULP-4.

This functional divergence was further supported by reciprocal transgenic rescue experiments. Expression of *sulp-4* in *sulp-7*-expressing tissues failed to rescue the embryonic lethality associated with loss of *sulp-7*, indicating that SULP-4 cannot substitute for SULP-7 function. In contrast, expression of *sulp-7* within the excretory cell partially rescued the physiological defects associated with loss of *sulp-4*. This asymmetry suggests that SULP-7 retains functional capabilities that overlap with those of SULP-4, whereas the converse is not true. One interpretation is that SULP-7 can transport one or more substrates normally handled by SULP-4, such as sulfate [48], while also possessing an additional transport activity that cannot be provided by SULP-4. Although the identity of this putative unique substrate remains unknown, molybdate is an attractive candidate given the strong genetic, physiological, and biochemical evidence linking SULP-7 to molybdenum homeostasis described in this study.

## Methods

### C. elegans husbandry

*C. elegans* strains were cultured using established protocols [42, 83]. Briefly, animals were cultured at 20°C on nematode growth media (NGM) seeded with wild-type *E. coli* (OP50), Moco+ *E. coli* (BW25113), or Moco- *E. coli* (JW0764-2, *ΔmoaA753::kan*) [84]. Bristol N2 was used as the wild-type *C. elegans* strain in this study. Unless otherwise stated, the outcrossed *sulp-7(ok3752)* strain (USD1184) was used for all applicable experiments. Referenced *C. elegans* strains were described previously; all others were generated for this study. The complete strain list is provided below.

N2 (wild type) [42]

GR3055, *suox-1(mg663)/tmC24 [F23D12.4(tmIs1240) unc-9(tm9719)] X* [5]

GR3056, *cth-2(mg599); suox-1(mg663)/tmC24 [F23D12.4(tmIs1240) unc-9(tm9719)] X* [5]

GR2269, *suox-1(gk738847) X* [5]

USD1011, *moc-4(ok2571)/tmC18 [dpy-5(tmIs1200)] I; suox-1(gk738847) X* [40]

GR2253, *moc-4(ok2571) I* [5]

GR2260, *cdo-1(mg622) X* [5]

USD989, *moc-4(ok2571) I; cdo-1(mg622) X* [40]

RB1436, *sulp-1(ok1639) I* [85]

RB1366, *sulp-2(ok1551) X* [85]

RB1369, *sulp-2(ok1554) X* [85]

USD1033, *sulp-4(rae319) V* [54]

RB1082, *sulp-5(ok1048) V* [85]

VC3021, *sulp-7(ok3751) X* [85]

VC3045, *sulp-7(ok3752) X* [85]

RB2134, *sulp-8(ok2842) V* [85]

USD1166, *samt-1(tm5500) IV*, outcrossed 4X to wild type

USD1184, *sulp-7(ok3752) X,* outcrossed 4X to wild type

USD1202, *cth-2(mg599) II; sulp-7(ok3752) X*

USD1232, *him-5(e1490) oxTi405 V; sulp-7(ok3752) X*

USD1234, *cdo-1(mg622) sulp-7(ok3752) X*

USD1263, *sulp-7(ok3752) X; raeEx129 (Psulp-7::SULP-7::GFP)*

USD1274, *sulp-7(ok3752) X; raeEx137 (Psulp-7::SULP-7::GFP)*

USD1275, *sulp-7(ok3752) X; raeEx138 (Psulp-7::SULP-7::GFP)*

USD1276, *sulp-7(ok3752) X; raeEx139 (Psulp-7::SULP-7::GFP)*

USD1367, *sulp-7(ok3752) X; raeEx169 (Psulp-7::SULP-4::GFP)*

USD1368, *sulp-7(ok3752) X; raeEx170 (Psulp-7::SULP-4::GFP)*

USD1372, *xdh-1(ok3234) IV; sulp-4(rae319) V; raeEx172 (Psulp-4::SULP-7::GFP)*

USD1411, *xdh-1(ok3234) IV; sulp-4(rae319) V; raeEx192 (Psulp-4::SULP-7::GFP)*

USD1412, *xdh-1(ok3234) IV; sulp-4(rae319) V; raeEx193 (Psulp-4::SULP-7::GFP)*

USD1413, *xdh-1(ok3234) IV; sulp-4(rae319) V; raeEx194 (Psulp-4::SULP-7::GFP)*

USD1414, *xdh-1(ok3234) IV; sulp-4(rae319) V; raeEx195 (Psulp-4::SULP-7::GFP)*

USD1465, *sulp-7(ok3752) X; raeEx204 (Pmyo-3::SULP-7::GFP)*

USD1472, *sulp-7(ok3752) X; raeEx208 (Pmyo-3::SULP-7::GFP)*

USD1473, *sulp-7(ok3752) X; raeEx209 (Pmyo-3::SULP-7::GFP)*

USD1494, *sulp-7(ok3752) X; raeEx213 (Pvha-6::SULP-7::GFP)*

USD1495, *sulp-7(ok3752) X; raeEx214 (Pvha-6::SULP-7::GFP)*

USD1496, *sulp-7(ok3752) X; raeEx215 (Pvha-6::SULP-7::GFP)*

USD1497, *sulp-7(ok3752) X; raeEx216 (Pvha-6::SULP-7::GFP)*

USD1528, *sulp-7(ok3752) X; raeEx230 (Psng-1::SULP-7::GFP)*

USD1529, *sulp-7(ok3752) X; raeEx231 (Psng-1::SULP-7::GFP)*

USD1530, *sulp-7(ok3752) X; raeEx232 (Psng-1::SULP-7::GFP)*

USD1531, *sulp-7(ok3752) X; raeEx233 (Pcol-10::SULP-7::GFP)*

USD1538, *sulp-7(ok3752) X; raeEx238 (Pcol-10::SULP-7::GFP)*

USD1539, *sulp-7(ok3752) X; raeEx239 (Pcol-10::SULP-7::GFP)*

USD1638, *sulp-7(ok3752) X; raeEx264 (Psulp-7::AtMOT1)*

USD1639, *sulp-7(ok3752) X; raeEx265 (Psulp-7::AtMOT1)*

USD1640, *sulp-7(ok3752) X; raeEx266 (Psulp-7::AtMOT1)*

To generate USD1166, USD1184, USD1202, USD1232, and USD1234, animals were mated using standard *C. elegans* husbandry techniques and the following genetic loci were monitored using PCR. The *samt-1(tm5500)* deletion was assessed with PCR using the following primers: 5’-aacaaaattcccactggcgc-3’, 5’-tgtagtaggtccggcgaaaa-3’, and 5’-aaacaagtgcaaggctgtcc-3’. The *sulp-7(ok3752)* deletion was assessed with PCR using the following primers: 5’-acgagtacggaggttgaagc-3’, 5’-tggcgtggcaaagcaaca-3’, and 5’-gaacaaatccggtaacgcgg-3’. The *cth-2(mg599)* single nucleotide polymorphism was assessed by PCR amplification followed by Sanger sequencing using the following primers: 5’-tcactgcgtacaacagcaca-3’ and 5’-attgaaactttcggcgtgtc-3’. The *cdo-1(mg622)* single nucleotide polymorphism was assessed by PCR amplification and Sanger sequencing using the following primers: 5’-gcaaatgagtggcgaagatt-3’ and 5’-cgccgattgactaacctcat-3’ [5].

### Plasmid generation and transgenesis

Plasmids were generated using Gibson Assembly cloning techniques with a pBluescript plasmid backbone (New England Biolabs) [86, 87]. The *sulp-7d* locus was amplified from wild-type *C. elegans* genomic DNA from the beginning of the 5’ UTR to 198bp downstream of the 3’ UTR including all exons and introns. For plasmids with green fluorescent protein (GFP), the *sulp-7* stop codon was removed and GFP was added at the end of the last *sulp-7* exon followed by a stop codon and the *sulp-7* 3’ UTR. For the *Psulp-7::SULP-4::GFP* plasmid, the *SULP-4::GFP* locus was amplified from pTS1, a construct previously demonstrated to rescue *sulp-4* loss of function [48, 54]. For *Psulp-7::AtMOT1,* the complete *A. thaliana* MOT1 coding sequence was codon-optimized for *C. elegans* and commercially synthesized (Integrated DNA Technologies). The *sulp-7* promoter was 939bp upstream of the *sulp-7* start codon. The *sulp-4* promoter was 1,330bp upstream of the *sulp-4* start codon. The tissue-specific promoters used in this work are *vha-6* (intestine), *myo-3* (muscle), *sng-1* (neurons), and *col-10* (hypodermis). The *vha-6* promoter was 934bp upstream of the *vha-6* start codon. The *myo-3* promoter was 2,168bp upstream of the *myo-3* start codon. The *sng-1* promoter was 2,080bp upstream of the *sng-1* start codon. The *col-10* promoter was 1,129bp upstream of the *col-10* start codon. Plasmid sequences were verified by commercial nanopore-based long-read sequencing (Plasmidsaurus). Plasmids generated for this work are listed below:

pRF2, *(Psulp-7::SULP-7::GFP)*

pRF3, *(Psulp-4::SULP-7::GFP)*

pRF4, *(Psulp-7::SULP-4::GFP)*

pRF9, *(Pvha-6::SULP-7::GFP)*

pRF10, *(Psng-1::SULP-7::GFP)*

pRF11, *(Pmyo-3::SULP-7::GFP)*

pRF12, *(Pcol-10::SULP-7::GFP)*

pRF20, *(Psulp-7::AtMOT1)*

Transgenic *C. elegans* with extrachromosomal arrays were generated by micro-injecting the gonad of young adult animals with an injection mix consisting of a plasmid of interest (20 ng/µl), the *Pmyo-2::mCherry* co-injection marker (2 ng/µl), and KB+ ladder (78 ng/µl, New England Biolabs) [88]. Two to five independently derived transgenic strains were obtained carrying the extrachromosomal arrays listed above and maintained by selecting animals based on the expression of the fluorescent mCherry protein in the pharynx.

### C. elegans larval development and embryonic viability assays

*C. elegans* were synchronized at the first larval (L1) stage following established protocols [83]. Briefly, day 1 adult *C. elegans* were treated with a bleach and sodium hydroxide solution (20% Bleach, 0.25M NaOH) with vigorous shaking for seven minutes. Embryos were subsequently washed three times in M9 buffer and incubated overnight in M9 buffer to allow for embryo hatching and L1 synchronization.

To assay larval developmental rates, synchronized L1 *C. elegans* were cultured for 72 hours under indicated experimental conditions, and live animals were imaged as described in Microscopy. Animal length was measured using ImageJ (NIH) by measuring from tip of head to the end of the tail [89].

To determine the hatching rate of wild-type and mutant *C. elegans*, embryos were obtained from synchronized adult *C. elegans* cultured under indicated experimental conditions. Embryos were then assessed for hatching approximately 24 hours later.

To assess the hatching rate of animals shifted to Moco- conditions, synchronized L1 wild-type, *sulp-7(ok3752),* or *moc-4(ok2571)* animals were seeded onto either Moco+ or Moco- *E. coli* and cultured until the L4 larval stage. L4 animals were transferred to Moco+ or Moco- *E. coli* and incubated for 15-20 minutes to reduce carryover of bacteria from the initial food source. Animals were then transferred to the final dietary Moco condition. Embryos produced by these animals were assessed for hatching approximately 24 hours after transfer.

To quantify the hatching rate of embryos from mated mothers, L4 *sulp-7(ok3752)* hermaphrodites were mated with wild-type or *sulp-7(ok3752)* males. The embryonic hatching rate was quantified in embryos obtained from mated *sulp-7(ok3752)* mothers or mothers heterozygous for the *sulp-7(ok3752)* mutation.

For all supplementation experiments, compounds were added directly to the agar media at the indicated concentrations. For experiments shown in Figure 4D and Supplementary Figures 2C and 2G, *C. elegans* were cultured on Noble Agar Minimal Media (NAMM) as described previously and fed 10X concentrated *E. coli* [39]. For bacterial supplementation experiments (**Fig. S2C**), bacteria were cultured overnight in LB supplemented with 0, 5, or 100µM sodium molybdate prior to concentrating and plating. Supplements used in this study included sodium molybdate, sodium sulfite, sodium sulfate, sodium tungstate, zinc(II) sulfate heptahydrate, copper(II) sulfate, manganese(II) sulfate monohydrate, and ammonium iron(II) sulfate hexahydrate.

### Quantification of C. elegans xanthine stone penetrance

The percentage of animals that develop a xanthine stone was assessed as previously described [54]. Briefly, synchronized adults were assessed daily for the formation of a xanthine stone. Xanthine stones were visually determined based upon presence of bright auto fluorescent objects in the posterior intestine that were also opaque when observed by brightfield microscopy. Each animal that had a xanthine stone at any point during the assay was scored positive and counted towards the overall stone penetrance. Xanthine stone penetrance was quantified as the percentage of animals that had a stone over the course of the assay. If animals went missing or died before the end of the assay, they were not included in the final analyses.

### Protein extraction and western blot analysis

Western blot analysis was conducted using crude lysates from *C. elegans* according to established methods [90, 91]. Briefly, *C. elegans* lysates were obtained from approximately 15,000 adult or 500,000-2,000,000 embryos that were subsequently frozen in liquid nitrogen. Samples were lysed using a BeadBug 6 microtube homogenizer (Benchmark) in microtubes containing high-impact Zirconium beads (1.5mm, Benchmark). 400µl lysis buffer (20mM Hepes, 150mM NaCl, 1mM EDTA, 0.5% Triton X-100, pH 7.5) was added to each sample and subsequently subjected to four rounds of homogenization (30 seconds at 4000rpm) at 4°C with five-minute breaks on ice in between each round. Samples were then incubated on ice for 30 minutes, pelleted for 20 minutes at 3000rpm, and the supernatant was isolated from the cell pellets and used same day for SUOX-1 activity assays or stored at −80°C for western blot analysis. Protein concentration of lysates was determined using the Pierce BCA protein assay (Thermo Fisher Scientific).

For western blot analyses, 50µg of protein from *C. elegans* adult lysates or 20µg of protein from embryo lysates was loaded into a NuPAGE 4-12% Bis-Tris gel (Invitrogen) with MOPS SDS running buffer (50mM MOPS, 50mM Tris Base, 0.1% SDS, 1mM EDTA, pH 7.7, 0.01-0.09% N,N-dimethylformamide, Invitrogen) and separated at 124V for 90-120 minutes. The gel was wet transferred to a nitrocellulose membrane (Invitrogen) with Transfer Buffer (48mM Tris, 39mM Glycine, 20% Methanol) for 90 minutes at 35V on ice. The membrane was washed once in TBS-T (20mM Tris-HCl pH 7.4, 100mM NaCl, 0.1% Tween-20), blocked for 60 minutes in TBS-T containing 5% milk, and incubated in primary antibody diluted in TBS-T 5% milk overnight at 4°C. The membrane was then washed in TBS-T followed by a 60-minute incubation in the secondary antibody diluted in TBS-T 5% milk. The membrane was washed again, incubated in 1:1 Immobilon Western Chemiluminescent HRP Substrate (Millipore Sigma) for one minute, and imaged using the ChemiDoc MP (Bio-Rad) chemiluminescent detector. Colorimetric exposures were used to capture the Novex Sharp Pre-stained Protein Standard loaded into each gel (Invitrogen). The antibodies used in this manuscript are listed below:

1° SUOX-1 (1:8000), rabbit polyclonal, Eurogentec (custom antibody), generous gift of Dr. Ralf Mendel
1° GAPDH, mouse monoclonal, Invitrogen (AM4300, lot # 3035436)
2° HRP (1:10000), goat anti-rabbit IgG, Invitrogen (G21234, lot # 2397926)
2° HRP (1:10000), goat anti-mouse IgG (H and L), Invitrogen (62-6520, lot # YJ379813)

### Detection and quantification of C. elegans sulfite oxidase activity

Sulfite oxidase (SUOX-1) activity measurements were calculated from *C. elegans* protein extracts based on established methods assessing the sulfite-dependent enzymatic reduction of cytochrome c [40, 49]. In brief, 50µl of sample containing 50µg of *C. elegans* lysate was loaded into a 96-well plate. 180µl of the SUOX-1 activity buffer (100 mM Tris–HCl, 0.1 mM EDTA, 0.04 mM cytochrome C_ox_ (from bovine heart, Millipore Sigma), pH 8.5) was added to each well and incubated on ice for five minutes. To initiate the reaction, 20μl of 5mM sodium sulfite solution was added to each well. For the control wells, 20μl of water was added. Immediately after adding sulfite or water, absorption was measured at 550nm (Cytation3, BioTek). Absorbance at 550nm was monitored for 60 minutes with one measurement taken every 52 seconds. To eliminate non-specific cytochrome c reduction, the water control was subtracted from the sample with sulfite. These reaction curves were then used to determine the change in absorption over time. Linear regression analysis was performed using GraphPad Prism to determine SUOX-1 activity for each sample normalized to the amount of protein loaded (GraphPad Software, LLC). One unit (U) was defined as an increase in absorbance at 550nm of 1.0 per minute.

### Metal content analyses

To prepare *C. elegans* samples for inductively coupled plasma mass spectrometry (ICP-MS), synchronized day one adult *C. elegans* were harvested from experimental conditions with magnesium-free M9 buffer followed by two additional washes and a one-hour rocking period to remove any residual bacterial cells. Animals were washed one final time before freezing in liquid nitrogen. Each sample was subsequently freeze-dried (Harvest Right) and weighed prior to ICP-MS analysis. Metal content for each sample was normalized to dry weight.

To prepare bacteria for ICP-MS, Moco+ or Moco- *E. coli* were cultured overnight at 37°C with shaking (120rpm) in 150mL of LB. Overnight cultures were pelleted and washed in magnesium-free M9 buffer three times. The bacterial pellets were frozen in liquid nitrogen before freeze-drying (Harvest Right). Each pellet was weighed prior to ICP-MS analysis. Metal content for each sample was normalized to dry weight.

The elemental analyses (manganese, iron, copper, zinc, and molybdenum) of wild-type or *sulp-7(ok3752)* mutant *C. elegans* was performed on 10.7-22.2mg of tissue (approximately 20,000 freeze-dried day one adult *C. elegans*) or 136-162mg of dry bacterial samples. Each sample was digested in 200μl (*C. elegans*) or 400µL (bacteria) of concentrated HNO_3_ at 90°C for one hour. Following digestion, samples were diluted to a working volume of 1.4-2ml followed by an additional 5X dilution for *C. elegans* samples or 20X dilution for bacterial samples to prepare for elemental analysis. All dilutions were performed with 1% HNO_3_. An Agilent 8900 triple quad equipped with an SPS autosampler was used for ICP-MS analysis. The system was operated at a radio frequency power of 1550 W with an argon plasma gas flow rate of 15 L/min and an argon carrier gas flow rate of 0.9 L/min. To avoid multi atomic or doubly charged interferences, elements were measured in kinetic energy discrimination mode using a He flow of 5 ml/min. Data were quantified using weighed, serial dilutions of a multi-element standard (CEM 2, (VHG Labs, VHG654 SM70B-100) manganese, iron, copper, zinc) and a single element standard for molybdenum (Spex CertiPrep, CLMO9-2Y).

### Microscopy

Low magnification brightfield and fluorescent image were collected using a Nikon SMZ25 microscope equipped with a Hamamatsu Orca flash 4.0 digital camera using NIS-Elements software (Nikon). High magnification differential interference contrast (DIC) and fluorescence images (**Fig. 5A-D**) were collected using a Nikon CSU-W1 SoRa super resolution microscope. We used a 488nm laser with respective emission filters, 20X objective (**Fig. 5A**) and 40X Oil N.A.1.3 objective (**Fig. 5B-D**), and SoRa magnification of 2.8X for head, intestine, and gonad images (**Fig. 5B-D**). A Hamamatsu ORCA-FusionBT camera was used to acquire images. SoRa images were deconvolved using NIS Elements Analysis software (Nikon). All images were processed and analyzed using ImageJ [89]. All imaging was performed on live animals paralyzed using sodium azide.

### Statistics

Unpaired Welch’s T-test or Ordinary One-Way ANOVA with Tukey’s, Dunnett’s, or Šidák’s multiple comparisons tests was used to determine significant interactions across two groups (t-test), all groups (Tukey’s), multiple groups compared to a control group (Dunnett’s), or between two indicated groups when more than two groups are graphed (Šidák’s). Statistical analyses are stated in figure legends. All statistical analyses were performed using GraphPad Prism software (GraphPad Software, LLC). Information regarding numerical data, sample size, and individuals scored per biological replicate are found in Table S4.

## Acknowledgements

Research reported in this publication was supported by the National Institute of General Medical Sciences of the National Institutes of Health under award number R35GM146871 (to K.W.). We thank the CGC for providing some of the *C. elegans* strains used in this study (P40OD010440). We thank the National Bio-Resource Project (NBRP) for the *samt-1(tm5500) C. elegans* strain. We thank Dr. Kevin Oliphant and Dr. Ralf Mendel for generously providing the SUOX-1 antibody. We thank Dr. Indra Chandrasekar, Dr. Brook Busselman, and the Sanford Research Imaging core for their help with super-resolution image acquisition and processing (P30GM145398). ICP-MS measurements were performed in the OHSU Elemental Analysis Core with partial support from NIH (S10OD028492).

## Author contributions

Conceptualization: Robin R. Fettig and Kurt Warnhoff.

Investigation: Robin R. Fettig, Brandon Johnson, Sushila Bhattacharya, Jennifer Snoozy, Vanessa J. An, Sophia G. Miller, and Martina Ralle.

Writing, original draft: Robin R. Fettig and Kurt Warnhoff.

Writing, review and editing: Robin R. Fettig, Brandon Johnson, Sushila Bhattacharya, Jennifer Snoozy, Vanessa J. An, Sophia G. Miller, and Martina Ralle.

Supervision: Martina Ralle and Kurt Warnhoff.

Funding acquisition: Martina Ralle and Kurt Warnhoff.

## Supplemental Materials

**Supplemental Figure 1:**
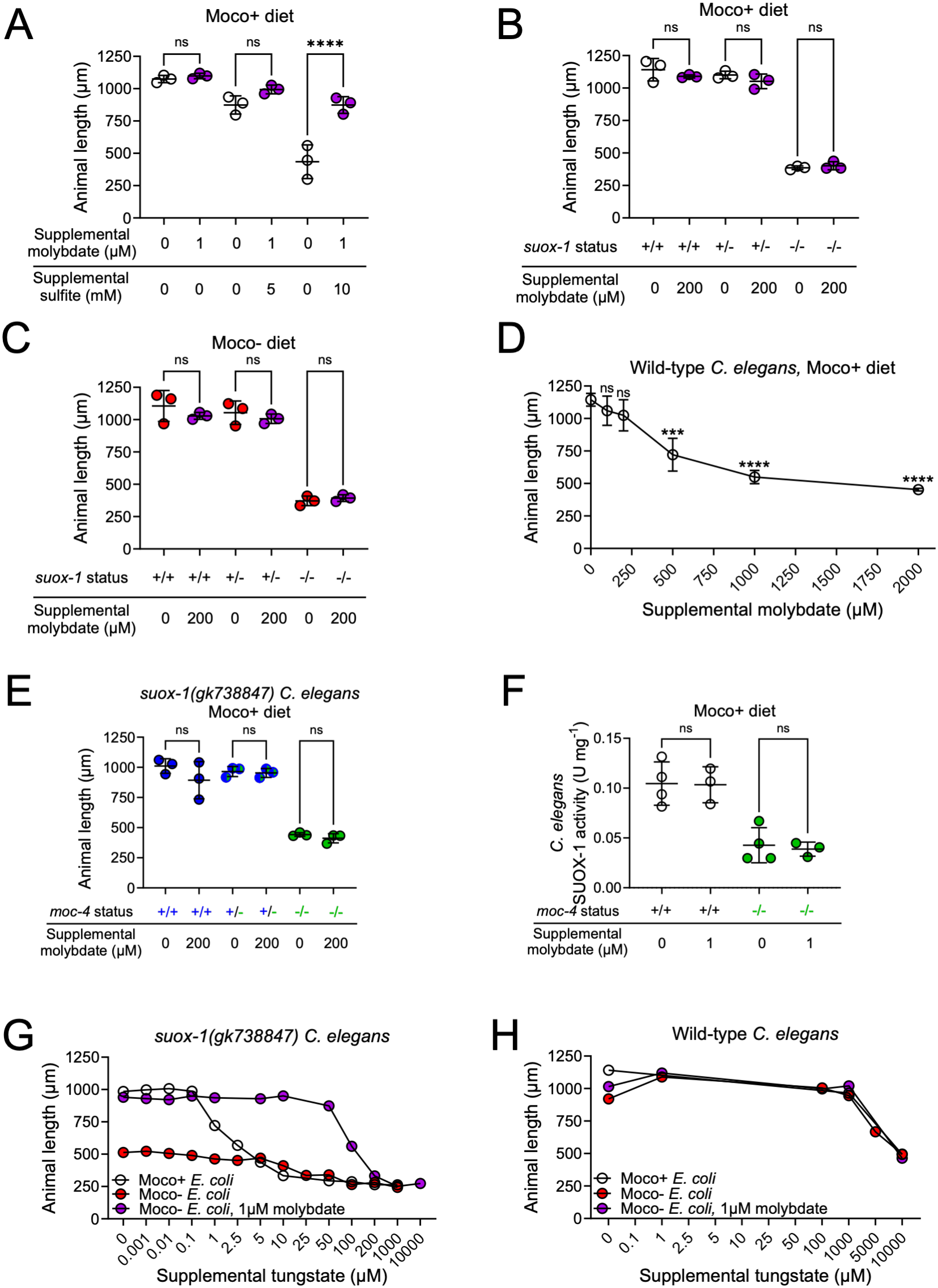
**A)** Animal length was quantified for wild-type *C. elegans* cultured from L1 for 72 hours on Moco+ *E. coli* with and without 1µM sodium molybdate and challenged with 0, 5, or 10mM sodium sulfite. n=3 biological replicates with 15 animals measured per replicate. ns, not significant; ****, p<0.0001; one-way ANOVA with Šidák’s multiple comparisons test. **B,C)** Animal length was quantified for wild-type, *suox-1(mg663)/+,* and *suox-1(mg663) C. elegans* cultured from L1 for 72 hours on **B)** Moco+ *E. coli* or **C)** Moco- *E. coli* supplemented with or without 200µM sodium molybdate. n=3 biological replicates with 15 animals measured per replicate. ns, not significant; one-way ANOVA with Šidák’s multiple comparisons test. **D)** Animal length was quantified for wild-type *C. elegans* cultured from L1 for 72 hours on Moco+ *E. coli* supplemented with 0, 100, 200, 500, 1000, or 2000µM sodium molybdate. n=3 biological replicates with 15 animals measured per replicate. ns, not significant; ***, p<0.001; ****, p<0.0001 when compared to the non-supplemented control; one-way ANOVA with Dunnett’s multiple comparisons test. **E)** Animal length was quantified for *suox-1(gk738847), moc-4(ok2571)/+; suox-1(gk738847),* and *moc-4(ok2571); suox-1(gk738847) C. elegans* cultured from L1 for 72 hours on Moco+ *E. coli* supplemented with or without 200µM sodium molybdate. n=3 biological replicates with 15 animals measured per replicate. ns, not significant; one-way ANOVA with Šidák’s multiple comparisons test. **F)** SUOX-1 activity was measured in adult *cdo-1(mg622)* and *moc-4(ok2571); cdo-1(mg622) C. elegans* cultured on Moco+ *E. coli* supplemented with or without 1µM sodium molybdate. n=3-4 biological replicates. ns, not significant; one-way ANOVA with Šidák’s multiple comparisons test. **G)** Animal length was quantified for *suox-1(gk738847) C. elegans* cultured from L1 for 72 hours on Moco+ or Moco- *E. coli* supplemented with or without 1µM sodium molybdate and co-supplemented with 0, 0.001, 0.01, 0.1, 1, 2.5, 5, 10, 25, 50, 100, 200, 1000, or 10000µM sodium tungstate. n=1 biological replicate with 15 animals measured. **H)** Animal length was quantified for wild-type *C. elegans* cultured from L1 for 72 hours on Moco+ or Moco- *E. coli* supplemented with or without 1µM sodium molybdate and co-supplemented with 0, 1, 100, 1000, 5000, or 10000µM sodium tungstate. n=1 biological replicate with 15 animals measured.

**Supplemental Figure 2:**
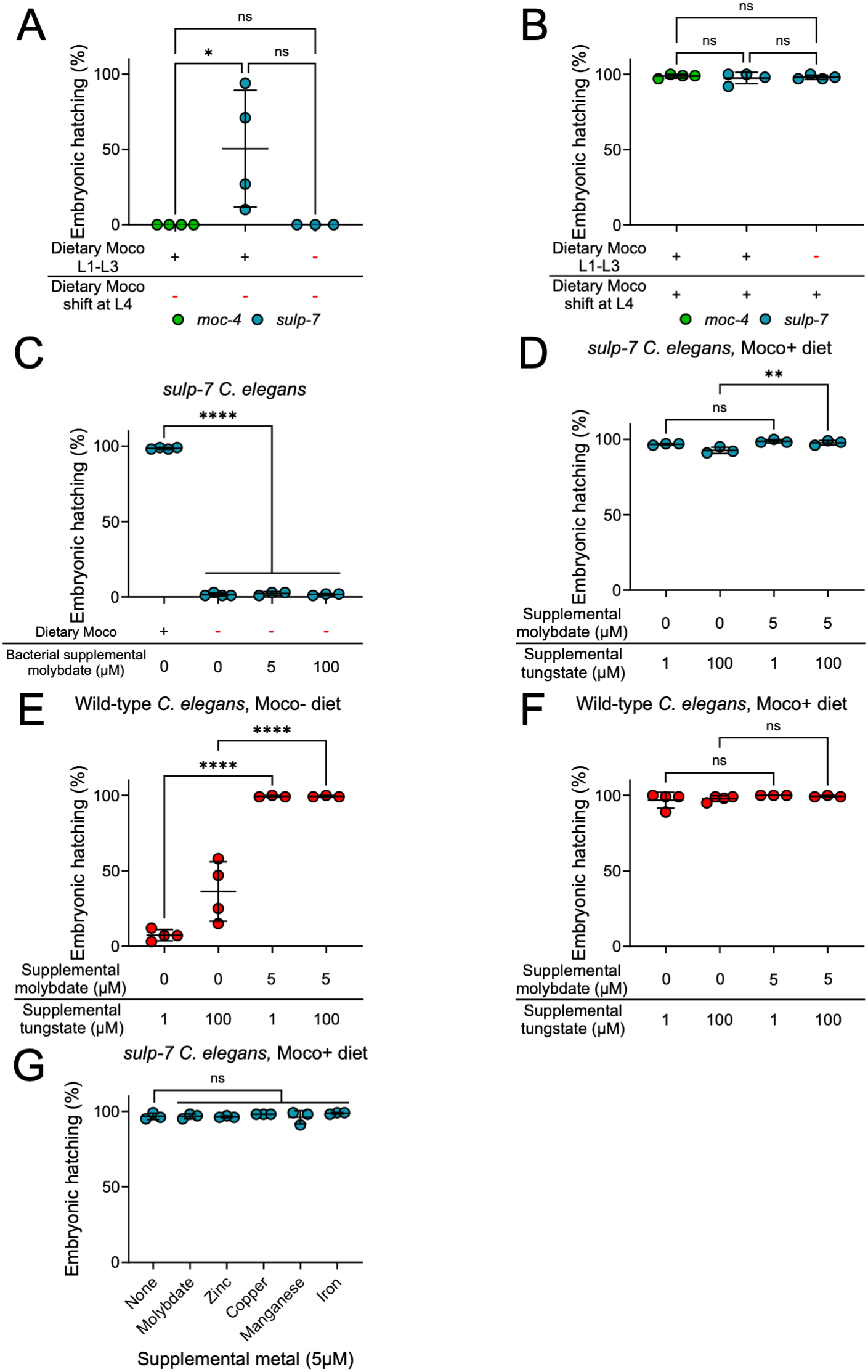
**A,B)** Embryonic hatching of progeny from *moc-4(ok2571)* or *sulp-7(ok3752)* mothers shifted at L4 onto **A)** Moco- *E. coli* or **B)** Moco+ *E. coli* was quantified. The x-axis indicates maternal dietary Moco conditions from L1-L3 (top) and dietary Moco conditions from L4 through adulthood (bottom). n=3-4 biological replicates with 64-170 embryos assessed per replicate. ns, not significant; *, p<0.05; one-way ANOVA with Tukey’s multiple comparisons test. **C)** Embryonic hatching of progeny from *sulp-7(ok3752)* mothers cultured on NAMM with bacteria grown in the presence of 0, 5, or 100µM supplemental sodium molybdate was quantified. n=3-4 biological replicates with 71-235 embryos assessed per replicate. ****, p<0.0001; one-way ANOVA with Dunnett’s multiple comparisons test. **D-F)** Embryonic hatching of progeny from **D)** *sulp-7(ok3752)* or **E, F)** wild-type mothers cultured on Moco+ or Moco- *E. coli* supplemented with or without 5µM sodium molybdate and co-supplemented with 1 or 100µM sodium tungstate was quantified. n=3-4 biological replicates with 81-216 embryos assessed per replicate. ns, not significant; **, p<0.01; ****, p<0.0001; one-way ANOVA with Šidák’s multiple comparisons test. **G)** Embryonic hatching of progeny from *sulp-7(ok3752)* mothers cultured on NAMM with Moco+ *E. coli* supplemented with or without 5µM molybdate, zinc, copper, manganese, or iron was quantified. n=3 biological replicates with 80-170 embryos assessed per replicate. ns, not significant; one-way ANOVA with Dunnett’s multiple comparisons test.

**Supplemental Figure 3:**
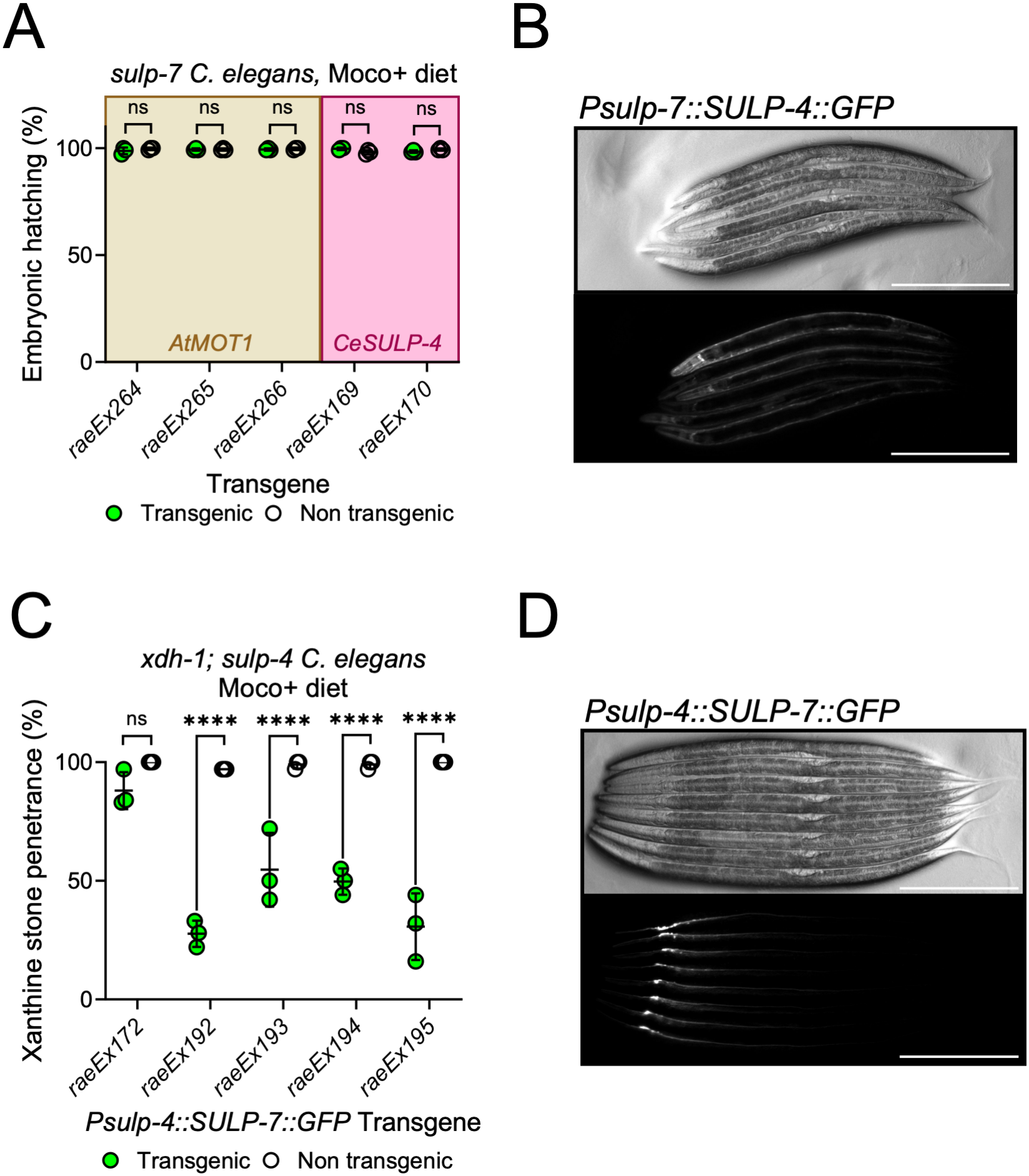
**A)** Embryonic hatching of transgenic and non-transgenic *sulp-7(ok3752) C. elegans* expressing *Psulp-7::AtMOT1* or *Psulp-7::SULP-4::GFP* cultured on Moco+ *E. coli* was quantified. n=3 biological replicates with 85-260 embryos assessed per replicate. ns, not significant; one-way ANOVA with Šidák’s multiple comparisons test. **B**) Brightfield (top) and fluorescence (bottom) images of L4 *sulp-7(ok3752) C. elegans* expressing *Psulp-7::SULP-4::GFP*. Scale bar is 250µm. **C)** Xanthine stone penetrance of transgenic and non-transgenic *xdh-1(ok3234); sulp-4(rae319) C. elegans* expressing *Psulp-4::SULP-7::GFP* cultured on Moco+ *E. coli* was quantified. n=3 biological replicates with 29-46 animals assessed per replicate. ns, not significant; ****, p<0.0001; one-way ANOVA with Šidák’s multiple comparisons test. **D)** Brightfield (top) and fluorescence (bottom) images of L4 *xdh-1(ok3234); sulp-4(rae319) C. elegans* expressing *Psulp-4::SULP-7::GFP*. Scale bar is 250µm.

**Supplemental Figure 4:**
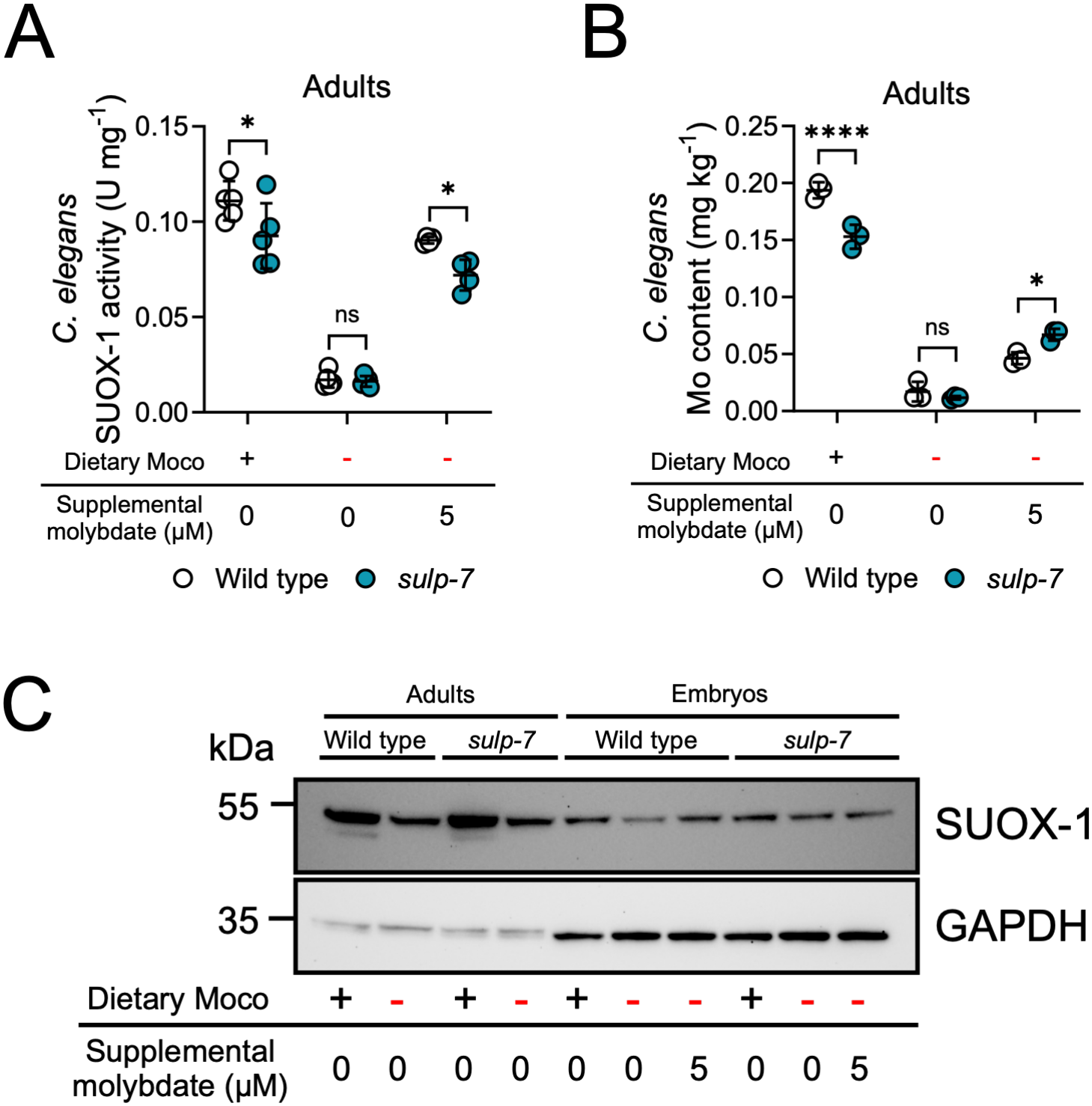
**A)** SUOX-1 activity and **B)** molybdenum content were measured in adult wild-type and *sulp-7(ok3752) C. elegans* cultured on Moco+ or Moco- *E. coli* supplemented with or without 5µM sodium molybdate. n=3-5 biological replicates. Ns, not significant; *, p<0.05; ****, p<0.0001; one-way ANOVA with Šidák’s multiple comparisons test. **C)** SUOX-1 protein content was visualized in extracts from adult and embryonic wild-type and *sulp-7(ok3752) C. elegans* cultured on Moco+, Moco-, or Moco- *E. coli* supplemented with or without 5µM sodium molybdate. GAPDH (1:20000 dilution) is displayed as a loading control.

**Supplemental Figure 5:**
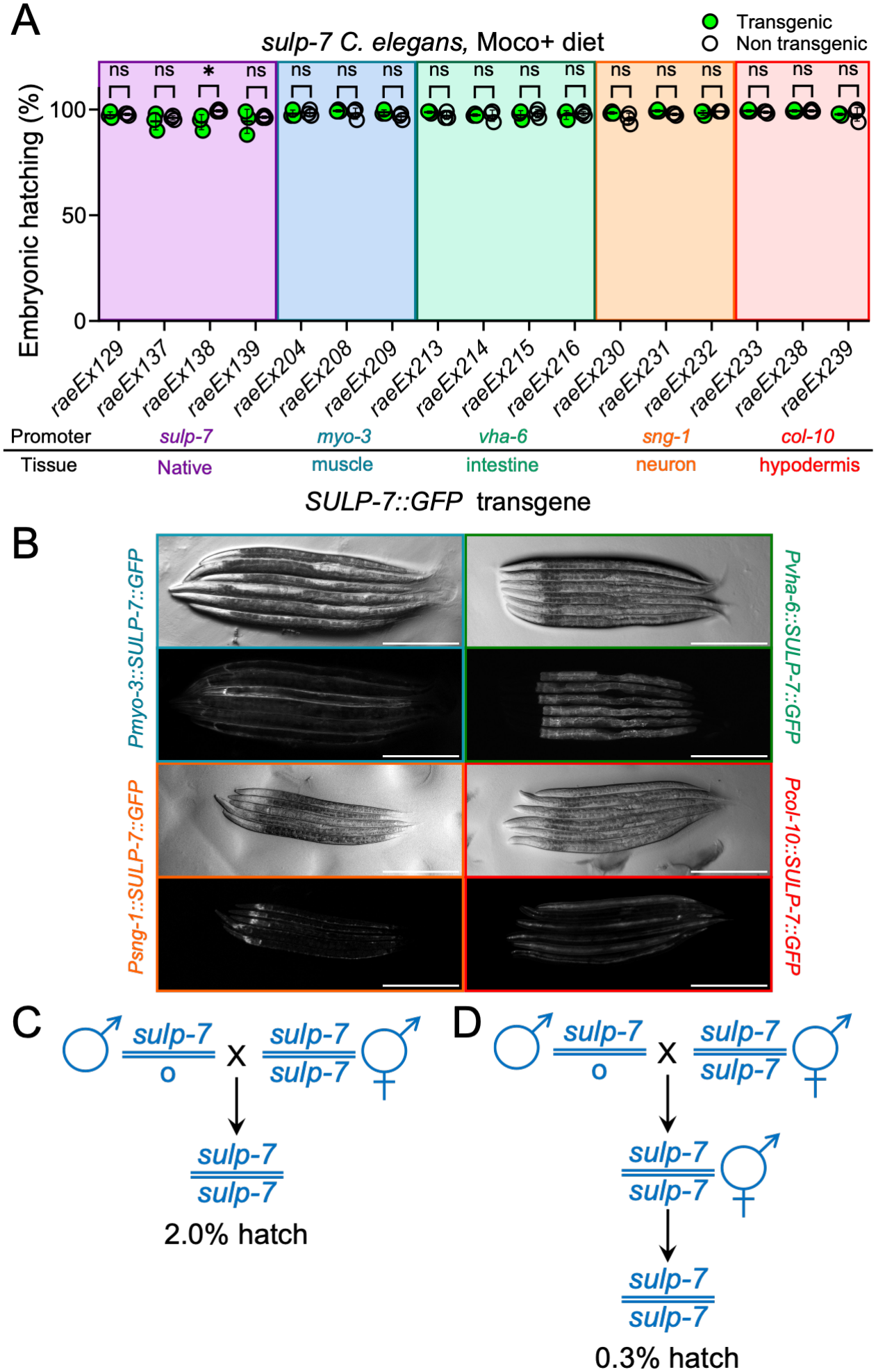
**A)** Embryonic hatching of transgenic and non-transgenic *sulp-7(ok3752) C. elegans* expressing *SULP-7::GFP* under the control of the *sulp-7*, *myo-3*, *vha-6*, *sng-1*, or *col-10* promoters was quantified on Moco+ *E. coli*. n=3 biological replicates with 64-159 embryos assessed per replicate. ns, not significant; *, p<0.05; one-way ANOVA with Šidák’s multiple comparisons test. **B)** Brightfield (top) and fluorescence (bottom) images of L4 *sulp-7(ok3752) C. elegans* expressing various *SULP-7::GFP* tissue-specific rescue transgenes. Scale bar is 250µm. **C)** Embryonic hatching of progeny from *sulp-7(ok3752)* mothers mated with *sulp-7(ok3752)* males was quantified on Moco- *E. coli*. n=4 biological replicates with 743 embryos assessed across all replicates. **D)** Embryonic hatching of progeny from *sulp-7(ok3752)* mothers derived from the cross described in panel C was quantified on Moco- *E. coli*. n=4 biological replicates with 569 embryos assessed across all replicates.

**Supplementary Table 1:** Manganese, iron, copper, and zinc metal content of synchronized wild-type *C. elegans* cultured on Moco+ or Moco- *E. coli* supplemented with 0, 1, or 100µM sodium molybdate was quantified. n=3 biological replicates with 20,000 animals assessed per replicate. One-way ANOVA with Šidák’s multiple comparisons test used to determine significant differences in metal content between non-supplemented and supplemented groups. Calculated p-values are listed.

**Supplementary Table 2:** Manganese, iron, copper, and zinc metal content of Moco+ and Moco- *E. coli* was quantified. n=3 biological replicates. One-way ANOVA with Šidák’s multiple comparisons test used to determine significant differences in metal content between Moco+ and Moco- *E. coli*. Calculated p-values are listed.

**Supplementary Table 3:** Manganese, iron, copper, and zinc metal content of synchronized wild-type and *sulp-7(ok3752) C. elegans* cultured on Moco+ or Moco- *E. coli* supplemented with 0 or 5µM sodium molybdate was quantified. n=3 biological replicates with 20,000 animals assessed per replicate. One-way ANOVA with Šidák’s multiple comparisons test used to determine significant differences in metal content between wild-type and *sulp-7(ok3752)*. Calculated p-values are listed.

**Supplementary Table 4:** Raw data and information regarding sample sizes and biological replicates.

## References

1. Mendel, R.R., The molybdenum cofactor. J Biol Chem, 2013. 288(19): p. 13165–72.

2. Huang, X.Y., D.W. Hu, and F.J. Zhao, Molybdenum: More than an essential element. J Exp Bot, 2022. 73(6): p. 1766–1774.

3. Weiss, M.C., et al., The physiology and habitat of the last universal common ancestor. Nat Microbiol, 2016. 1(9): p. 16116.

4. Zhang, Y. and V.N. Gladyshev, Molybdoproteomes and evolution of molybdenum utilization. J Mol Biol, 2008. 379(4): p. 881–99.

5. Warnhoff, K. and G. Ruvkun, Molybdenum cofactor transfer from bacteria to nematode mediates sulfite detoxification. Nat Chem Biol, 2019. 15(5): p. 480–488.

6. Warnhoff, K., et al., Protein-bound molybdenum cofactor is bioavailable and rescues molybdenum cofactor-deficient C. elegans. Genes Dev, 2021. 35(3-4): p. 212–217.

7. Hassan, A.H., et al., The structural principles underlying molybdenum insertase complex assembly. Protein Sci, 2023. 32(9): p. e4753.

8. Spiegel, R., et al., Molybdenum cofactor deficiency: A natural history. J Inherit Metab Dis, 2022. 45(3): p. 456–469.

9. Atwal, P.S. and F. Scaglia, Molybdenum cofactor deficiency. Mol Genet Metab, 2016. 117(1): p. 1–4.

10. Lin, Y., et al., A neonate with molybdenum cofactor deficiency type B. Transl Pediatr, 2021. 10(4): p. 1039–1044.

11. Ichida, K., et al., Mutations associated with functional disorder of xanthine oxidoreductase and hereditary xanthinuria in humans. Int J Mol Sci, 2012. 13(11): p. 15475–95.

12. Claerhout, H., et al., Isolated sulfite oxidase deficiency. J Inherit Metab Dis, 2018. 41(1): p. 101–108.

13. Krausze, J., et al., The structure of the Moco carrier protein from Rippkaea orientalis. Acta Crystallogr F Struct Biol Commun, 2020. 76(Pt 9): p. 453–463.

14. Mendel, R.R. and T. Kruse, Cell biology of molybdenum in plants and humans. Biochim Biophys Acta, 2012. 1823(9): p. 1568–79.

15. Leimkühler, S., M.M. Wuebbens, and K.V. Rajagopalan, The History of the Discovery of the Molybdenum Cofactor and Novel Aspects of its Biosynthesis in Bacteria. Coord Chem Rev, 2011. 255(9-10): p. 1129–1144.

16. Self, W.T., et al., Molybdate transport. Res Microbiol, 2001. 152(3-4): p. 311–21.

17. Oliphant, K.D., et al., The Neurospora crassa molybdate transporter: Characterizing a novel transporter homologous to the plant MOT1 family. Fungal Genet Biol, 2022. 163: p. 103745.

18. Aguilar-Barajas, E., et al., Bacterial transport of sulfate, molybdate, and related oxyanions. Biometals, 2011. 24(4): p. 687–707.

19. McNicholas, P.M., S.A. Rech, and R.P. Gunsalus, Characterization of the ModE DNA-binding sites in the control regions of modABCD and moaABCDE of Escherichia coli. Mol Microbiol, 1997. 23(3): p. 515–24.

20. Anderson, L.A., et al., Characterisation of the molybdenum-responsive ModE regulatory protein and its binding to the promoter region of the modABCD (molybdenum transport) operon of Escherichia coli. Eur J Biochem, 1997. 246(1): p. 119–26.

21. Walkenhorst, H.M., S.K. Hemschemeier, and R. Eichenlaub, Molecular analysis of the molybdate uptake operon, modABCD, of Escherichia coli and modR, a regulatory gene. Microbiol Res, 1995. 150(4): p. 347–61.

22. Rech, S., U. Deppenmeier, and R.P. Gunsalus, Regulation of the molybdate transport operon, modABCD, of Escherichia coli in response to molybdate availability. J Bacteriol, 1995. 177(4): p. 1023–9.

23. Grunden, A.M., et al., Repression of the Escherichia coli modABCD (molybdate transport) operon by ModE. J Bacteriol, 1996. 178(3): p. 735–44.

24. Maunders, E.A., et al., The Impact of Chromate on Pseudomonas aeruginosa Molybdenum Homeostasis. Front Microbiol, 2022. 13: p. 903146.

25. Gil-Díez, P., et al., MtMOT1.2 is responsible for molybdate supply to Medicago truncatula nodules. Plant Cell Environ, 2019. 42(1): p. 310–320.

26. Gasber, A., et al., Identification of an Arabidopsis solute carrier critical for intracellular transport and inter-organ allocation of molybdate. Plant Biol (Stuttg), 2011. 13(5): p. 710–8.

27. Weber, J.N., R. Minner-Meinen, and D. Kaufholdt, The Mechanisms of Molybdate Distribution and Homeostasis with Special Focus on the Model Plant Arabidopsis thaliana. Molecules, 2023. 29(1).

28. Tomatsu, H., et al., An Arabidopsis thaliana high-affinity molybdate transporter required for efficient uptake of molybdate from soil. Proc Natl Acad Sci U S A, 2007. 104(47): p. 18807–12.

29. Minner-Meinen, R., et al., Physiological Importance of Molybdate Transporter Family 1 in Feeding the Molybdenum Cofactor Biosynthesis Pathway in Arabidopsis thaliana. Molecules, 2022. 27(10).

30. Baxter, I., et al., Variation in molybdenum content across broadly distributed populations of Arabidopsis thaliana is controlled by a mitochondrial molybdenum transporter (MOT1). PLoS Genet, 2008. 4(2): p. e1000004.

31. Weber, J.N., et al., Moonlighting Arabidopsis molybdate transporter 2 family and GSH-complex formation facilitate molybdenum homeostasis. Commun Biol, 2023. 6(1): p. 801.

32. Tejada-Jiménez, M., et al., A high-affinity molybdate transporter in eukaryotes. Proc Natl Acad Sci U S A, 2007. 104(50): p. 20126–30.

33. Tejada-Jimenez, M., A. Galvan, and E. Fernandez, Algae and humans share a molybdate transporter. Proc Natl Acad Sci U S A, 2011. 108(16): p. 6420–5.

34. Wohlschlager, T., et al., Methylated glycans as conserved targets of animal and fungal innate defense. Proc Natl Acad Sci U S A, 2014. 111(27): p. E2787–96.

35. Sinclair, J. and I. Hamza, Lessons from bloodless worms: heme homeostasis in C. elegans. Biometals, 2015. 28(3): p. 481–9.

36. Yuan, X., et al., Topologically conserved residues direct heme transport in HRG-1-related proteins. J Biol Chem, 2012. 287(7): p. 4914–24.

37. Dietrich, N., D.L. Schneider, and K. Kornfeld, A pathway for low zinc homeostasis that is conserved in animals and acts in parallel to the pathway for high zinc homeostasis. Nucleic Acids Res, 2017. 45(20): p. 11658–11672.

38. Warnhoff, K., et al., The Nuclear Receptor HIZR-1 Uses Zinc as a Ligand to Mediate Homeostasis in Response to High Zinc. PLoS Biol, 2017. 15(1): p. e2000094.

39. Bruinsma, J.J., et al., Identification of mutations in Caenorhabditis elegans that cause resistance to high levels of dietary zinc and analysis using a genomewide map of single nucleotide polymorphisms scored by pyrosequencing. Genetics, 2008. 179(2): p. 811–28.

40. Oliphant, K.D., et al., Obtaining the necessary molybdenum cofactor for sulfite oxidase activity in the nematode Caenorhabditis elegans surprisingly involves a dietary source. J Biol Chem, 2023. 299(1): p. 102736.

41. Snoozy, J., et al., moc-6/MOCS2A is necessary for molybdenum cofactor synthesis in C. elegans. MicroPubl Biol, 2022. 2022.

42. Brenner, S., THE GENETICS OF CAENORHABDITIS ELEGANS. Genetics, 1974. 77(1): p. 71–94.

43. Corsi, A.K., B. Wightman, and M. Chalfie, A Transparent Window into Biology: A Primer on Caenorhabditis elegans. Genetics, 2015. 200(2): p. 387–407.

44. Na, H., et al., C. elegans MRP-5 Exports Vitamin B12 from Mother to Offspring to Support Embryonic Development. Cell Rep, 2018. 22(12): p. 3126–3133.

45. Boratyn, G.M., et al., Domain enhanced lookup time accelerated BLAST. Biol Direct, 2012. 7: p. 12.

46. Liu, X.Z., et al., Prestin, a cochlear motor protein, is defective in non-syndromic hearing loss. Hum Mol Genet, 2003. 12(10): p. 1155–62.

47. Wall, S.M., J.W. Verlander, and C.A. Romero, The Renal Physiology of Pendrin-Positive Intercalated Cells. Physiol Rev, 2020. 100(3): p. 1119–1147.

48. Sherman, T., et al., The abts and sulp families of anion transporters from Caenorhabditis elegans. Am J Physiol Cell Physiol, 2005. 289(2): p. C341–51.

49. Cohen, H.J., et al., Hepatic sulfite oxidase. Congruency in mitochondria of prosthetic groups and activity. J Biol Chem, 1972. 247(23): p. 7759–66.

50. Klein, J.M. and G. Schwarz, Cofactor-dependent maturation of mammalian sulfite oxidase links two mitochondrial import pathways. J Cell Sci, 2012. 125(Pt 20): p. 4876–85.

51. Wu, W., et al., Efficient activation of sulfite autoxidation process with copper oxides for iohexol degradation under mild conditions. Sci Total Environ, 2019. 695: p. 133836.

52. Robinett, N.G., R.L. Peterson, and V.C. Culotta, Eukaryotic copper-only superoxide dismutases (SODs): A new class of SOD enzymes and SOD-like protein domains. J Biol Chem, 2018. 293(13): p. 4636–4643.

53. Harris, E.D., Copper as a cofactor and regulator of copper,zinc superoxide dismutase. J Nutr, 1992. 122(3 Suppl): p. 636–40.

54. Snoozy, J., et al., XDH-1 inactivation causes xanthine stone formation in Caenorhabditis elegans which is inhibited by SULP-4-mediated anion exchange in the excretory cell. PLoS Biol, 2025. 23(9): p. e3003410.

55. Rae, T.D., et al., Undetectable intracellular free copper: the requirement of a copper chaperone for superoxide dismutase. Science, 1999. 284(5415): p. 805–8.

56. Scott, D. and N.K. Amy, Molybdenum accumulation in chlD mutants of Escherichia coli. J Bacteriol, 1989. 171(3): p. 1284–7.

57. Mendoza, A.D., et al., Lysosome-related organelles contain an expansion compartment that mediates delivery of zinc transporters to promote homeostasis. Proc Natl Acad Sci U S A, 2024. 121(7): p. e2307143121.

58. Roh, H.C., et al., Lysosome-related organelles in intestinal cells are a zinc storage site in C. elegans. Cell Metab, 2012. 15(1): p. 88–99.

59. Johnson, J.L., et al., The pterin component of the molybdenum cofactor. Structural characterization of two fluorescent derivatives. J Biol Chem, 1984. 259(9): p. 5414–22.

60. Kramer, S.P., et al., The structure of the molybdenum cofactor. Characterization of di-(carboxamidomethyl)molybdopterin from sulfite oxidase and xanthine oxidase. J Biol Chem, 1987. 262(34): p. 16357–63.

61. Mistrík, P., et al., Mammalian prestin is a weak Cl⁻/HCO₃⁻ electrogenic antiporter. J Physiol, 2012. 590(22): p. 5597–610.

62. Scott, D.A. and L.P. Karniski, Human pendrin expressed in Xenopus laevis oocytes mediates chloride/formate exchange. Am J Physiol Cell Physiol, 2000. 278(1): p. C207–11.

63. Yoshida, A., et al., Mechanism of iodide/chloride exchange by pendrin. Endocrinology, 2004. 145(9): p. 4301–8.

64. Freel, R.W., J.M. Whittamore, and M. Hatch, Transcellular oxalate and Cl-absorption in mouse intestine is mediated by the DRA anion exchanger Slc26a3, and DRA deletion decreases urinary oxalate. Am J Physiol Gastrointest Liver Physiol, 2013. 305(7): p. G520–7.

65. Ohana, E., et al., Solute carrier family 26 member a2 (Slc26a2) protein functions as an electroneutral SOFormula/OH-/Cl-exchanger regulated by extracellular Cl. J Biol Chem, 2012. 287(7): p. 5122–32.

66. Alper, S.L. and A.K. Sharma, The SLC26 gene family of anion transporters and channels. Mol Aspects Med, 2013. 34(2-3): p. 494–515.

67. Everett, L.A., et al., Pendred syndrome is caused by mutations in a putative sulphate transporter gene (PDS). Nat Genet, 1997. 17(4): p. 411–22.

68. Gee, H.Y., et al., Mutations in SLC26A1 Cause Nephrolithiasis. Am J Hum Genet, 2016. 98(6): p. 1228–1234.

69. Gieseler K., Q.H., and Benian G. M., Development, structure, and maintenance of C. elegans body wall muscle, in WormBook, M. Labouesse, Editor. 2017.

70. Lints, R.a.H., D.H., Reproductive system, somatic gonad, L.A. Herndon, Editor. 2009: WormAtlas.

71. Ono, K. and S. Ono, Two distinct myosin II populations coordinate ovulatory contraction of the myoepithelial sheath in the Caenorhabditis elegans somatic gonad. Mol Biol Cell, 2016. 27(7): p. 1131–42.

72. Killian, D.J. and E.J. Hubbard, C. elegans pro-1 activity is required for soma/germline interactions that influence proliferation and differentiation in the germ line. Development, 2004. 131(6): p. 1267–78.

73. Rose, K.L., et al., The POU gene ceh-18 promotes gonadal sheath cell differentiation and function required for meiotic maturation and ovulation in Caenorhabditis elegans. Dev Biol, 1997. 192(1): p. 59–77.

74. Chen, C., et al., An intercellular heme-trafficking protein delivers maternal heme to the embryo during development in C. elegans. Cell, 2011. 145(5): p. 720–31.

75. Marciano, O., et al., Histidine residues are important for preserving the structure and heme binding to the C. elegans HRG-3 heme-trafficking protein. J Biol Inorg Chem, 2015. 20(8): p. 1253–61.

76. Vuoti, E., et al., In utero deposition of trace elements and metals in tissues. J Trace Elem Med Biol, 2022. 73: p. 127042.

77. Grzesik-Gąsior, J., et al., Content of selected heavy metals in the umbilical cord blood and anthropometric data of mothers and newborns in Poland: preliminary data. Sci Rep, 2023. 13(1): p. 14077.

78. Jagodić, J., et al., Examination of Trace Metals and Their Potential Transplacental Transfer in Pregnancy. Int J Mol Sci, 2022. 23(15).

79. Perez-D’Gregorio, R.E. and R.K. Miller, Transport and endogenous release of vitamin B12 in the dually perfused human placenta. J Pediatr, 1998. 132(3 Pt 2): p. S35–42.

80. Graber, S.E., et al., Placental transport of vitamin B12 in the pregnant rat. J Clin Invest, 1971. 50(5): p. 1000–4.

81. Baker, H., et al., Role of placenta in maternal-fetal vitamin transfer in humans. Am J Obstet Gynecol, 1981. 141(7): p. 792–6.

82. Ashley, B., et al., Placental uptake and metabolism of 25(OH)vitamin D determine its activity within the fetoplacental unit. Elife, 2022. 11.

83. Stiernagle, T., Maintenance of C. elegans. WormBook. 2005-2018.

84. Baba, T., et al., Construction of Escherichia coli K-12 in-frame, single-gene knockout mutants: the Keio collection. Mol Syst Biol, 2006. 2: p. 2006.0008.

85. Consortium, C.e.D.M., large-scale screening for targeted knockouts in the Caenorhabditis elegans genome. G3 (Bethesda), 2012. 2(11): p. 1415–25.

86. Gibson, D.G., et al., Enzymatic assembly of DNA molecules up to several hundred kilobases. Nat Methods, 2009. 6(5): p. 343–5.

87. Gibson, D.G., et al., Creation of a bacterial cell controlled by a chemically synthesized genome. Science, 2010. 329(5987): p. 52–6.

88. Mello, C.C., et al., Efficient gene transfer in C.elegans: extrachromosomal maintenance and integration of transforming sequences. Embo j, 1991. 10(12): p. 3959–70.

89. Schindelin, J., et al., Fiji: an open-source platform for biological-image analysis. Nat Methods, 2012. 9(7): p. 676–82.

90. Mahmood, T. and P.C. Yang, Western blot: technique, theory, and trouble shooting. N Am J Med Sci, 2012. 4(9): p. 429–34.

91. Kreis, P., et al., ATM phosphorylation of the actin-binding protein drebrin controls oxidation stress-resistance in mammalian neurons and C. elegans. Nat Commun, 2019. 10(1): p. 486.

